# An archaeal satellite is a conditional parasite of a thermoacidophilic virus with A-form DNA

**DOI:** 10.64898/2026.12.04.771490

**Authors:** Victoria Sevillia, Ravi R. Sonani, Tomohiro Mochizuki, Edward H. Egelman, Mart Krupovic, Virginija Cvirkaite-Krupovic

**Author notes:** Correspondence to: Virginija Cvirkaite-Krupovic.

## Abstract

In natural habitats, each cell is likely to be exposed to multiple mobile genetic elements (MGE), with coinfecting MGEs displaying a spectrum of interactions from cooperative to antagonistic. Archaea are associated with a highly diverse mobilome, including viruses, plasmids and other types of MGEs. However, how archaeal MGEs interact with each other remains poorly understood. Here, we report the isolation of two virus-like MGEs, SoV and SoS, and characterize their interactions during co-infection of thermoacidophilic *Sulfurisphaera* hosts. SoV and SoS have linear dsDNA genomes of ∼27 and ∼6.5 kb, respectively, and share a subset of homologous genes. Proteomic analysis of the virus-like particles showed that the major structural proteins of both SoV and SoS are encoded by SoV, suggesting that SoS hijacks SoV structural proteins for intercellular spread. Cryo-EM analysis showed that SoV and SoS particles have a similar internal organization and genome compacted as protein-coated A-form DNA filaments. Infection experiments revealed that SoV is a bona fide virus, whereas the production of SoS is dependent on the presence of SoV. Notably, the nature of SoS interaction with SoV shifts from commensal-like regime to parasitism, depending on the SoS to SoV ratio. Transcriptomic analysis showed that SoV exhibits little transcriptional response to the presence of SoS in co-infected cells, whereas SoS adopts a radically distinct transcriptional program in the presence of SoV. Overall, we establish that SoV and SoS comprise a previously undescribed archaeal virus-satellite system and show that the nature of interactions between the two elements is context dependent, emphasizing the complexity of symbiotic relationships between coinfecting MGEs.

## INTRODUCTION

In natural environments, archaea exist in complex communities composed of diverse cellular organisms and their respective mobilomes^1–5^. Archaea are associated with a highly diverse mobilome, which includes multiple intracellular mobile genetic elements (MGEs), such as transposons and casposons^6–8^, diverse conjugative and cryptic plasmids^9,10^, and exogenous MGEs, namely, viruses, which are characterized by the ability to form particles that mediate their transfer between the host cells^11^. In addition, certain spindle-shaped viruses were reported to be associated with sub-viral agents, known as satellite nucleic acids^4,12–14^. Upon coinfection with a cognate virus, satellites hijack the structural proteins of the virus, which allows them to be transferred between the host cells in a virus-like fashion. Different types of MGEs exchange genes and thus the border between different MGE types is not strict. Indeed, transitions between different types of MGEs are believed to have played a key role in the evolution of the archaeal mobilome^15^. Due to competition for the same resources, the interactions between co-resident MGEs can be highly complex, spanning the whole spectrum of symbiotic relationships, from mutualistic to commensal, to parasitic^16^.

Viruses infecting archaea represent one of the least understood parts of the virosphere^17^. They are characterized by unique and diverse morphotypes (e.g., bottle-shaped, spindle-shaped, droplet-shaped) and contain unique gene repertoires with few homologs in the sequence databases^11,17^. It has been estimated that the majority of cells in extreme environments are infected with more than one virus^2^. Consistently, multiple archaeal strains harboring several MGEs have been reported^14,18–21^. However, only a handful of studies have investigated the interactions between co-infecting or co-resident viruses and other MGEs. Notably, several Halobacteriales- and Sulfolobales-infecting viruses were shown to interfere with the replication of co-infecting viruses^22–28^. For example, some viruses promote the acquisition of CRISPR spacers targeting the competing virus in the host CRISPR arrays^23,24^ or in a virus-borne mini-CRISPR arrays^25^. In contrast to these antagonistic interactions, two pairs of mutualistic haloarchaeal viruses have recently been reported^26–28^. The pleolipovirus SNJ2 encodes two pilins that assemble into type IV pili (T4P) that serve as primary receptors for the simulovirus SNJ1; in return, SNJ1 supports the genome replication of SNJ2^27^. Thus, both viruses benefit from each other’s presence, signifying a bona fide mutualistic interaction under the tested conditions. The pleolipovirus Tebi-PV1 and the spindle-shaped virus Tebi-SV1 stably co-exist in a *Halorubrum* host and share a putative transcriptional regulator that has been suggested to mediate their mutualistic relationship^28^.

Satellites are subviral agents that depend on a helper virus for essential functions required for their propagation. Satellites can be assigned to two major classes, satellite viruses and satellite nucleic acids. The canonical satellite viruses encode their own structural proteins but lack certain functions necessary for their intracellular replication, whereas satellite nucleic acids code for their own replication modules but lack the virion morphogenesis module and thus need to hijack the structural proteins of the helper virus for intercellular transmission. Satellites have been identified in all domains of life^29–33^. The extent and the nature of functions for which satellites depend on their helper viruses is highly variable. For example, virophages are dsDNA satellite viruses that hijack transcription machinery of giant viruses infecting protists or algae^34–36^. Bacterial satellites usually have small genomes (3-27 kb) and are found either integrated in the host chromosome or maintained as plasmids in the host cells. They are activated upon infection or induction of their helper (pro-)virus^29^. Most characterized bacterial satellites, including P4-like plasmids^37,38^, phage-inducible chromosomal islands (PICIs)^39^, minimalist PICIs (PICMIs)^40^ and PICI-like elements (PLEs)^41,42^, are satellite nucleic acids that hijack components of their helper virus capsids to package their own genome, producing smaller or helper-sized capsids. Recently, a satellite virus encoding its own virion morphogenesis proteins, but lacking the replication module was described, representing the first bona fide bacterial satellite virus^43^. Some bacterial satellites (e.g., PLEs) are parasites of their helper viruses while benefiting the host cell^41^, whereas others (e.g. PICIs, PICMIs) can benefit their helper phages (and the host) by providing defense against competing non-helper viruses^44^.

To date, only two archaeal virus satellites have been isolated: pSSVx from *Saccharolobus islandicus* REY15/4^45^, and pSSVi from *Saccharolobus solfataricus* P2^13^. Both satellites have dsDNA circular genomes of 5.7 kb and spread in the cell population in the presence of the helper fuselloviruses SSV1 or SSV2^46^. In the absence of virus infection, pSSVx exists as a plasmid and shares the replication gene *repA* with the cryptic pRN-like plasmids^47^. Upon coinfection with SSV1 or SSV2, pSSVx is packaged into small spindle-shaped particles^45^. pSSVi replicates either as an extrachromosomal circular plasmid or is integrated in the host chromosome^13,14^. Similar to pSSVx, the episomal form of pSSVi is encapsidated only in the presence of the helper virus SSV1 or SSV2.

More recently, a metagenomic analysis of hypersaline samples from the Danakil Depression, Ethiopia, revealed the presence of spindle-shaped virus-related circular elements (SRCEs) that encode plasmid-like replication proteins and two signature proteins of spindle-shaped viruses^4^. Therefore, the SRCEs were considered to represent satellites associated with haloarchaeal and nanohaloarchaeal spindle-shaped viruses. In addition, a 3.8 kb element was recently discovered in Asgard archaeal enrichment culture, present either as a circular element or integrated in the genome of a head-tailed virus. The element encodes a primase-like replication-associated protein but lacks morphogenetic module and represents the first putative Asgard virus satellite^48^. These recent discoveries suggest that satellites are widespread across the domain Archaea, although pSSVi and pSSVx remain the only two satellites that have been isolated and experimentally characterized to date.

Here, we report on the isolation of SoV and SoS, a pair comprising a helper virus and a satellite nucleic acid infecting thermoacidophilic archaea of the genus *Sulfurisphaera*. SoV represents the first isolated member of a previously undescribed virus family, and the first isolated virus infecting *Sulfurisphaera* species. Our data show that SoS depends on SoV for active genome replication and virion formation. Using cryo-electron microscopy (cryo-EM), we show that in the virions, the linear dsDNA genomes of SoV and SoS are packed in the A-conformation. Notably, we show that interactions between SoS and SoV range from commensal to parasitic, depending on their relative abundance. Transcriptomic data revealed that SoV gene expression is temporally regulated and has little effect on the expression of cellular genes. In contrast, SoS gene expression showed no apparent temporal regulation in the absence of SoV, but changed dramatically in the presence of SoV, suggesting the existence of a sensing mechanism which enables SoS to exploit SoV. Overall, SoV and SoS expand our appreciation of the complexity of inter-MGE interactions in archaea.

## RESULTS

### *S. ohwakuensis* strain 8-2 is infected by two virus-like elements

The environmental strain *Sulfurisphaera ohwakuensis* 8-2 was isolated from a terrestrial acidic hot spring in Kirishima, Japan^49^. Exponentially growing *S. ohwakuensis* 8-2 cultures were found to produce pleomorphic, pseudo-spherical virus-like particles (VLPs) (Figure 1a) that formed a band in cesium chloride (CsCl) density gradient, with a buoyant density of 1.27 ± 0.01 g/mL (Supplementary Figure S1). The size distribution of the VLPs analyzed by nanoflow cytometry revealed two distinct populations with diameters of ∼92 ± 4 nm and ∼65 ± 5 nm, respectively (Figure 1b), suggesting the presence of two different populations of VLPs.

**Figure 1.**
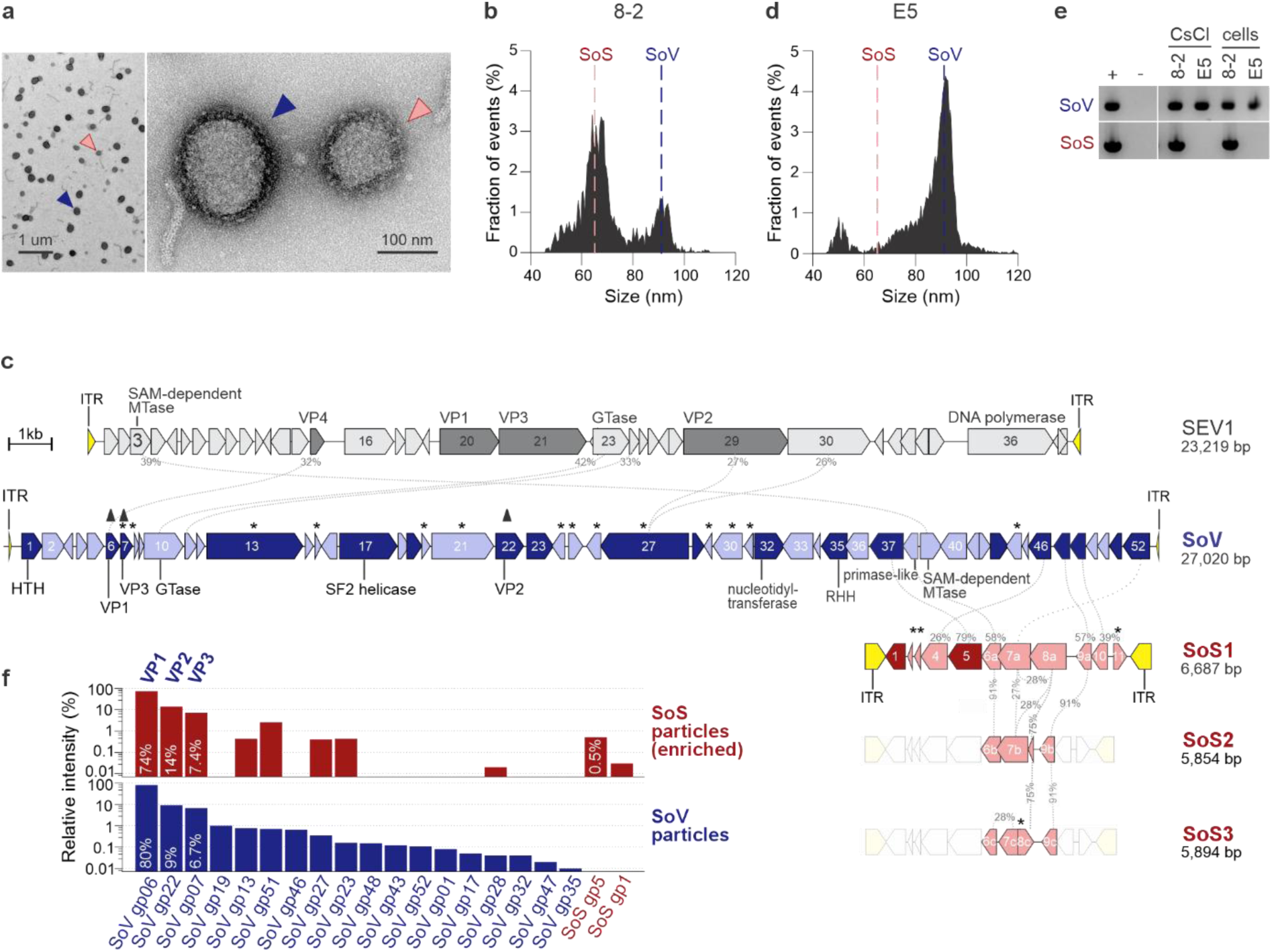
*S. ohwakuensis* 8-2 is infected by two virus-like mobile genetic elements. **a**, Transmission electron micrographs of virus-like particles (VLPs) purified from *S. ohwakuensis* 8-2 cultures. Larger and smaller particles are indicated by blue and pink arrows, respectively. **b**, Particle size distribution of VLPs purified from *S. ohwakuensis* 8-2 culture, determined by nano-flow cytometry. **c**, Genome maps of SoV and the three SoS variants. For SoS variants, the shared genomic regions are represented colorless with some transparency in SoS2 and SoS3 genomes, whereas the non-conserved ORFs which are unique to SoS2 and SoS3 are represented in pink. In all genomes, the predicted ORFs are represented with arrows. The homologous genes shared between genomes are connected by dashed grey lines, and the level of protein sequence identity in the homologous regions of these genes is indicated. The inverted terminal repeats (ITR) are represented by yellow arrows. In each genome, ORFs with a darker color represent structural proteins identified by mass spectrometry. In SoV genome, the three major structural proteins are indicated by dark triangles, and asterisks indicate proteins with at least one predicted transmembrane domain. HTH, Helix turn helix; VP, viral protein; GTase, glycosyltransferase; SF2 helicase, Superfamily 2 helicase; RHH, ribbon helix helix; SAM, S-adenosyl-methionine; MTase, methyltransferase. **d**, Particle size distribution of VLPs purified from the SoS-free strain *S. ohwakuensis* E5 culture, determined by nano-flow cytometry. **e**, PCR analysis of cells and VLPs purified from cultures of strains 8-2 and E5. **f**, Structural proteins in purified SoS (upper, red) and SoV particles (lower, blue) identified by LC-MS. The relative intensity of each structural protein was estimated as the normalized iBAQ value of each protein.

To determine whether the cells are chronically infected by a virus (or viruses), the total DNA from *S. ohwakuensis* 8-2 cells was subjected to a combination of short-read and long-read sequencing, whereas the DNA from CsCl-purified VLPs was sequenced using the short-read Illumina platform. Assembly of the cell-derived sequencing reads resulted in three contigs longer than 1.5 kb, including the circular cellular chromosome (2.9 Mbp, coverage 285.8; GenBank accession: CM199555), and two linear contigs of 27,020 bp and 6,687 bp with inverted terminal repeats (ITRs) of 55 and 485 bp, respectively, suggesting that the genomes are complete or near-complete. The reads derived from the DNA content of the VLPs mapped to the two linear genomes, proving that they are both contained within the VLPs. Therefore, we provisionally named the larger genome Sulfurisphaera ohwakuensis virus (SoV) and the shorter genome Sulfurisphaera ohwakuensis satellite (SoS; see below). Both SoV and SoS genomes have a GC content of ∼34%, similar to that of the cellular chromosome (∼32.4%), and contain 52 and 11 ORFs, respectively (Figure 1c).

#### SoV genome

Genome-scale homology search using BLASTN^50^ revealed that SoV genome shares 76.7% overall identity with the linear dsDNA genome of Sulfolobales Beppu virus 1 (SBV1), which was assembled from metagenomic data^5^. The two viruses share 85% (45/52) of proteins, with sequence identity ranging from 38.6% to 93.6%, and display high genome synteny (Supplementary Figure S2). Besides homologs identified in SBV1, only 23% (12/52) of SoV putative proteins have homologs in the non-redundant protein database, mostly corresponding to putative proteins encoded by archaeal viruses, the native host *Sulfurisphaera ohwakuensis* 8-2 and other archaea (Supplementary Data 1). Five putative SoV proteins have homologs in Sulfolobus ellipsoid virus 1 (SEV1)^51^, with amino acid sequence identity ranging from 26.4 to 40% (E-value ≤ 0.001). These include a glycosyltransferase (SoV_ORF10), a SAM-dependent methyltransferase (SoV_ORF39), a VP4-like structural protein (SoV_ORF06), a membrane associated VP2-like structural protein (SoV_ORF27) and one unannotated protein (SoV_ORF11). Combining the results of BLASTP homology searches and HMM profile-profile comparisons with HHpred^52^, putative functions were assigned to four additional ORFs, including superfamily 2 helicase (SoV_ORF17), carbohydrate nucleotidyltransferase (SoV_ORF32), primase-like protein (SoV_ORF38), and DNA-binding protein with the helix-turn-helix domain (SoV_ORF01). Thus, collectively, only 13% (7/52) of the predicted SoV proteins could be functionally annotated. Of the 52 proteins encoded by SoV, 15 contain predicted transmembrane domains. Genome-wide proteomic comparison of SoV and representative members of each family of viruses infecting Sulfolobales showed that SoV and SBV1 are only distantly related to SEV1 (Supplementary Figure S3). Indeed, SoV and SEV1 only share ∼10% of their genes. In addition, SEV1 encodes a protein-primed family B DNA polymerase (pPolB)^51^, whereas SoV and SBV1 lack an identifiable DNA polymerase and instead encode a primase-like protein, suggesting that the two types of viruses use different genome replication strategies. Thus, we propose that SoV and SBV1 represent a new virus family, which we propose naming “*Anankeviridae*”.

#### SoS genome

Manual inspection of the SoS assembly graph revealed three different likely paths to assemble a complete linear SoS genome, which we refer to as the SoS variants SoS1, SoS2 and SoS3 (Figure 1c; see Supplementary Note 1 and Supplementary Figure S4a for detailed description of the three SoS variants). To determine whether one of the SoS variants is dominant, we analyzed the sequencing depth of the three SoS variants. The coverage of the regions unique to SoS1, SoS2 and SoS3 was ∼140×, ∼75× and ∼60×, respectively (Supplementary figure S4b, Supplementary Data 2). The co-existence of the three SoS variants in the culture was further confirmed by PCR (Supplementary figure S4c). Hereafter, the SoS population is considered as a whole, unless stated otherwise. Analysis of the SoS genome using BLASTN for genome-scale homology search failed to identify genomes with significant similarity in the core nucleotide database. PSI-BLAST analysis showed that SoS homologs are exclusively encoded by SBV1 (4 proteins) and SoV (6 proteins). Notably, SoS1_ORF06a is homologous to SoV_ORF38 and encodes a putative primase-like protein.

#### Structural proteins of SoV and SoS

To further characterize SoV and SoS, we isolated *S. ohwakuensis* strain E5 that was infected only with SoV and purified SoV particles from this strain (Figure 1d and 1e; see Supplementary Note 2 for detailed description of strain E5). In parallel, SoS-enriched preparation was purified from the supernatant of 8-2 strain (Supplementary Figure S1; see Supplementary Note 2 for detailed description of SoS enrichment). To identify the structural proteins of SoV and SoS, SoV and SoS-enriched preparations were purified (see Methods) and analyzed by mass spectrometry. Three major structural proteins were identified in SoV, collectively accounting for 96% of the total relative abundance of the identified proteins, with the remaining 4% corresponding to 15 additional minor structural proteins (see Supplementary Data 3). The major structural proteins VP1, VP2 and VP3 are encoded by SoV ORFs 6, 22 and 7, and display a relative abundance of 80%, 9% and 6.7%, respectively (Figure 1f). VP1, the most abundant SoV structural protein, shows significant sequence identity (31.4%; E-value = 2e-05) to the SEV1 structural protein VP4^51^.

Analysis of the SoS particles revealed that their major structural proteins are the same as the ones found in SoV particles. In SoS particles, the SoV-encoded major structural proteins VP1, VP2 and VP3 accounted for 74%, 14% and 7.4% of the total relative abundance of proteins identified, respectively. Five SoV-encoded minor structural proteins found in SoV virions were also identified in SoS particles. Two SoS-encoded minor structural proteins absent in SoV were identified in the SoS particles, namely, SoS_ORF01 and SoS_ORF05. However, the two proteins were present at very low abundance and thus their role, if any, in virion assembly and structure remains unclear. Collectively, the mass spectrometry results demonstrated that the major structural proteins of SoS particles are encoded by SoV, with only one or two minor structural proteins contributed by SoS, indicating that SoS hijacks SoV structural proteins for virion production.

### SoV and SoS particles contain A-form DNA

To investigate the overall architecture of SoV and SoS virions and genome organization within their particles, we performed cryo-EM analysis of intact virions. Particles of both SoV and SoS displayed oval, somewhat pleomorphic morphology, measuring ∼80–90 nm in length and ∼50–60 nm in width for SoV, and ∼50–70 nm in length and ∼35–45 nm in width for SoS (Figure 2a and 2b). The pleomorphic nature of the particles hindered the high-resolution structure determination efforts. Nevertheless, cryo-EM analysis revealed that the particles display different features when imaged from the side and from the top. The side views of both SoV and SoS particles showed clear parallel striations, whereas the top views exhibited circular or spiral patterns (Figure 2a and 2b). These features suggest an ordered and repeating genome organization. To confirm this, we measured the spacing between the parallel striations in the side view, directly from the images (Figure 2a and 2b) and from the power spectra (Figure 2c and 2d). In both SoV and SoS, the spacing was ∼47 Å, indicating that genome is arranged similarly in both particles. Thus, even though the sizes of the SoV and SoS particles differ, their genome packing mechanism is likely to be conserved.

**Figure 2.**
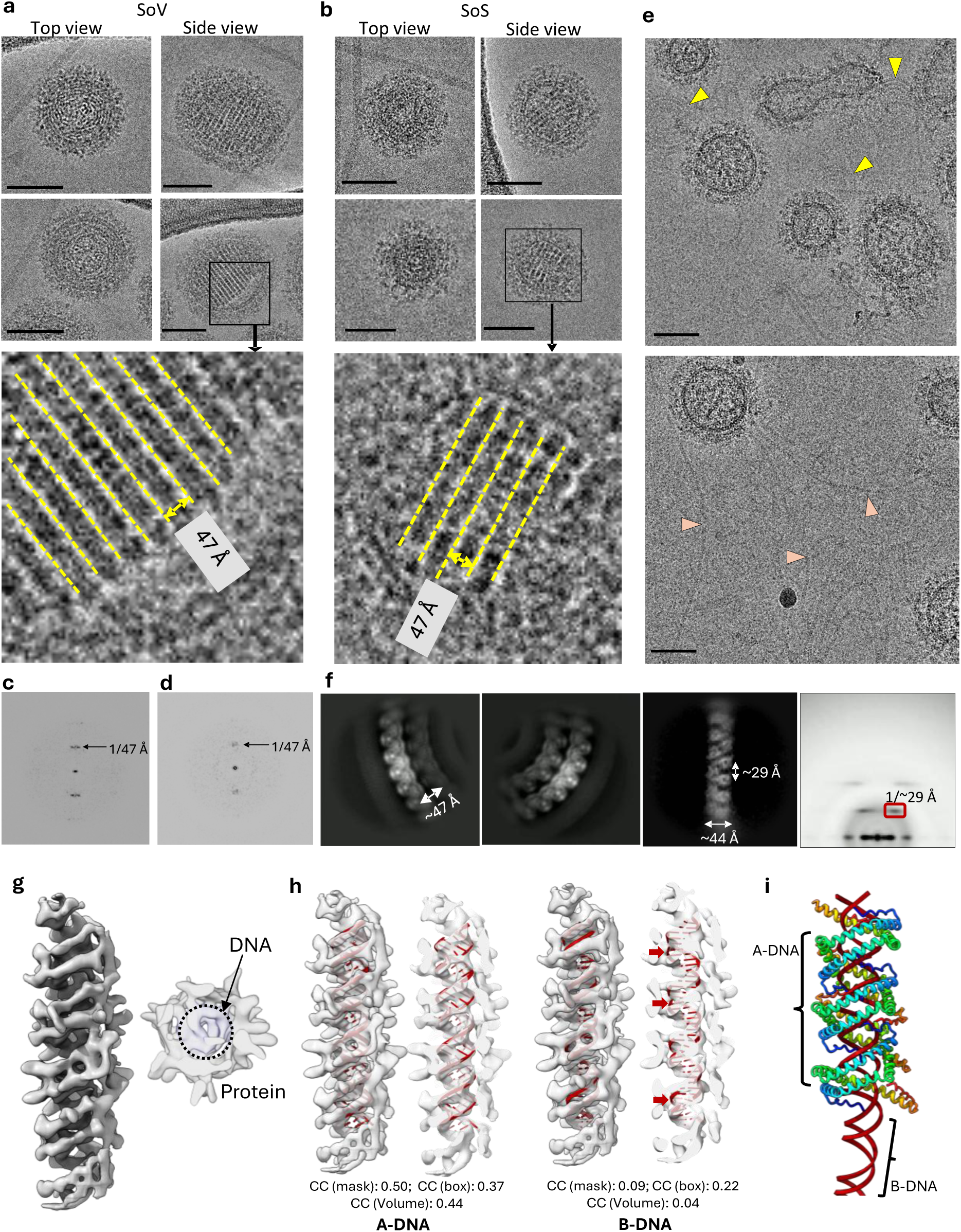
Cryo-electron microscopy (Cryo-EM) analysis of SoV and SoS particles and of their nucleoprotein filaments. **a**, Representative cryo-EM micrographs of SoV particles. Side views reveal ordered striations as indicated by yellow dashed lines in magnified view, while top views display spiral patterns, consistent with a spooling-raft model of genome packaging. **b**, Representative cryo-EM micrographs of SoS particles. **c**, Power spectrum of a representative SoV particle, showing a prominent peak at 1/(47 Å) corresponding to an inter-striation spacing of ∼47 Å. **d**, Power spectrum of a representative SoS particle, demonstrating a genome-packing organization similar to that of SoV, with a characteristic spacing of ∼47 Å. **e**, Representative cryo-EM micrographs showing nucleoprotein filaments extruding from disrupted virus particles. Yellow and red arrowheads indicate partially and fully unpacked filaments, respectively. **f**, Representative 2D class averages of partially and fully unpacked nucleoprotein filaments, along with the averaged power spectrum generated from vertically aligned filament segments. The 2D class averages and power spectrum reveal a characteristic ∼29 Å axial periodicity, a filament diameter of ∼44 Å, and an inter-filament spacing of ∼47 Å. **g**, Cryo-EM–reconstructed 3D volume (side and top views) of a single filament, showing helical density in the core corresponding to DNA, along with additional surface density attributed to DNA-binding proteins. **h,** Fitting of A-form and B-form DNA into the cryo-EM density map demonstrates a better fit for A-DNA. Red arrows indicate regions where B-DNA poorly fits the density. **i**, AlphaFold-predicted model of the nucleoprotein filament, supporting the adoption of an A-form DNA conformation upon encapsulation by the protein and revealing a dihedral arrangement of protein subunits within the asymmetric unit, suggesting a non-polar nature of the filament. Scale bars, ∼50 nm.

Since both SoV and SoS particles contain dsDNA, which has a diameter of ∼20 Å, the observed ∼47 Å spacing suggests that the DNA is associated with proteins, forming a nucleoprotein filament. To investigate this further, we disrupted the virus particles by prolonged incubation at 4°C, which resulted in spontaneous extrusion of genome filaments (Figure 2e). Partially and fully unpacked nucleoprotein filaments were identified as supercoiled bundles of nucleoprotein filaments and single nucleoprotein filaments, respectively. The 2D class averages of these filaments showed ∼44 Å wide nucleoprotein filaments packed with ∼47 Å inter-filament spacing (Figure 2f), indicating that the particle integrity is not required for the persistence of the interactions between adjacent spooled regions of the nucleoprotein filament. The power spectrum of separated filaments showed a layer line at ∼1/(29 Å), suggesting the helical periodicity of ∼29 Å within the filament (Figure 2f).

The structure of the filaments could only be reconstructed to ∼8 Å resolution (Figure 2g), likely due to flexibility of the filament and unpacking-induced heterogeneity. Nevertheless, the map clearly showed a central helical density consistent with DNA, surrounded by additional density that likely corresponds to a nucleocapsid protein, confirming the nucleoprotein nature of the observed filaments. The protein component of the nucleoprotein filaments is most likely VP1 (SoV_ORF06), the most abundant major structural protein identified in SoV and SoS particles. In filamentous viruses of the realm *Adnaviria*^53^ and icosahedral viruses of the family *Portogloboviridae*^54^, the DNA adopts A-form when bound by nucleocapsid proteins. To check the DNA conformation in SoV and SoS nucleoprotein filaments, we fitted both A-form and B-form DNA into a cryo-EM density map. Fitting of A-DNA was supported by better map-to-model cross correlation values (CC_mask_: 0.50; CC_box_: 0.37; CC_volume_: 0.44) as compared to the B-DNA (CC_mask_: 0.09; CC_box_: 0.22; CC_volume_: 0.04) (Figure 2h). We also used AlphaFold3 to model the VP1-dsDNA complex. The model showed that protein-bound DNA adopts A-form, whereas unbound regions remain in B-form (Figure 2i). VP1 appears to form dimers that wrap around the DNA with dihedral symmetry, suggesting a bipolar organization of the filament; however, this remains to be confirmed experimentally.

### Virus-host interactions

Under laboratory conditions, strain 8-2 chronically releases SoV and SoS particles without showing signs of lysis or growth defects (Figure 3a and 3b). Consistently, 8-2 forms lawns on solid medium without the presence of plaques or growth inhibition zones. The strain encodes five CRISPR arrays that include two spacers imperfectly targeting SoV (Supplementary Figure S8), suggesting long-term coevolution of SoV and 8-2.

**Figure 3.**
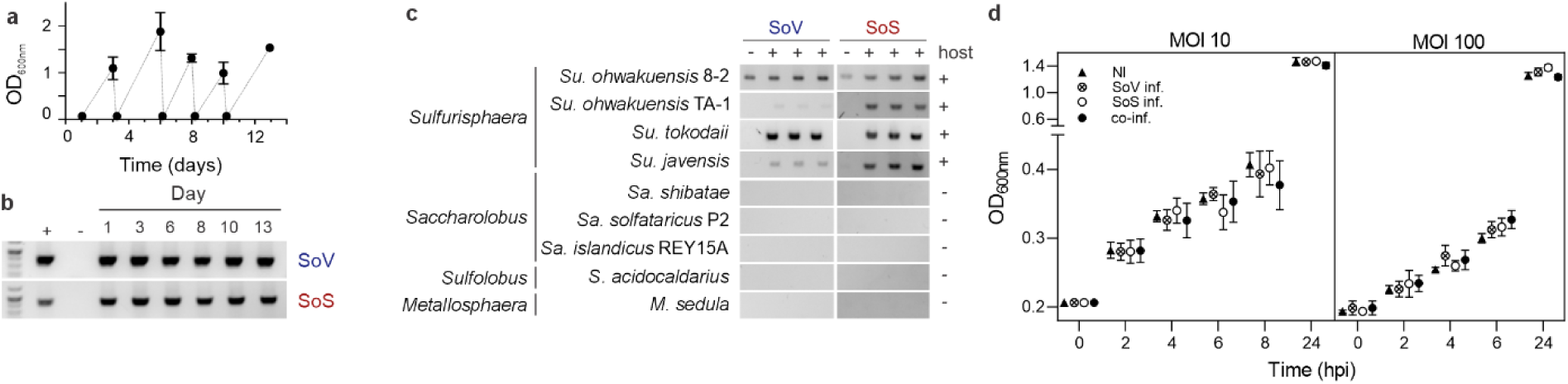
SoV and SoS establish a persistent infection. **a**, Mid-term growth of cultures of the native host *S. ohwakuensis* 8-2. Optical density (OD) at 600 nm was measured every two to three days for 13 days, before diluting the cultures to OD = 0.05. Error bars represent the standard deviation of three independent biological replicates. **b**, PCR analysis of the supernatant of an 8-2 culture revealing the persistent presence of SoV and SoS. The analysis was performed in triplicate, one representative replicate is shown. **c**, Host range of SoV and SoS determined via the PCR analysis of Sulfolobales spp. cells infected (+) or not (-) with a mixture of SoV and SoS. The cells were washed from unbound virus particles before analysis. Host strains are indicated with a symbol (+). **d**, Growth curve of *S. tokodaii* cultures infected with SoV, SoS, SoV and SoS, or non-infected with MOIs of 10 or 100. Error bars represent the standard deviation of three independent biological replicates. For both MOIs used, the cultures have the same growth kinetics. hpi, hours post-infection; NI, non-infected; co-inf., co-infection; inf, infection.

To determine the host range of SoV and SoS, all *Sulfurisphaera* strains available in public culture collections (n=3) as well as several other Sulfolobales strains from our laboratory collection were infected with the mixture of SoV and SoS. The obtained results indicate that SoV and SoS could infect *S. tokodaii* str. 7, *S. ohwakuensis* TA-1, and *S. javensis* KD-1, all members of the *Sulfurisphaera* genus^55,56^, whereas species from the other Sulfolobales genera were resistant to SoV and SoS (Figure 3c).

*S. tokodaii* str. 7 (hereafter, *S. tokodaii*) was used as a naive host to further characterize the infection of SoV and SoS. Exponentially growing cultures infected with SoV, SoS or a 1:1 mixture of SoV and SoS showed neither lysis nor growth retardation compared with the non-infected cultures (Figure 3d). Spotting of SoV and SoS preparations on the lawns of *S. tokodaii* did not result in plaque formation either. Therefore, we relied on qPCR to quantify SoV and SoS, and to monitor their infection dynamics.

### SoS is a conditional parasite of SoV

Mass spectrometry and cryo-EM showed that SoS hijacks SoV structural proteins, suggesting that SoS is a satellite that needs SoV to propagate in the cell population. To understand how SoV and SoS interact *in vivo*, we studied their infection dynamics in *S. tokodaii.* First, we determined the infection dynamics of SoV. Cultures of *S. tokodaii* were infected with SoV at the multiplicity of infection (MOI) of 100 (for explanation see Supplementary text) and monitored for SoV replication and virion production. The intracellular concentration of SoV genomes increased during the first 6 hours of infection and by 6 hpi reached ∼20 copies per cell (Figure 4b). At the same time, the first progeny virions were detected in the extracellular environment (Figure 4a), indicating that the infection cycle of SoV lasts for 6 h.

**Figure 4.**
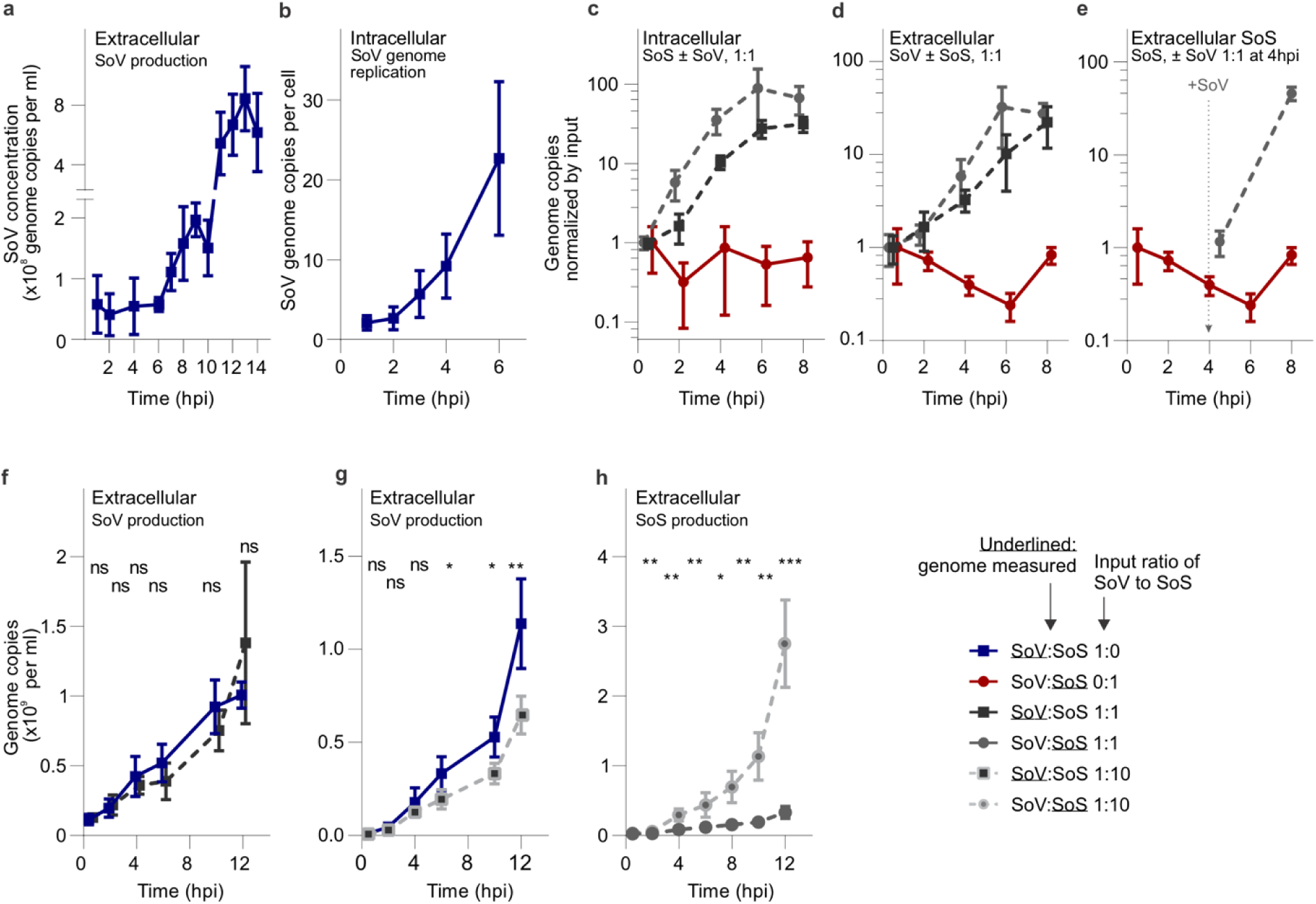
SoS is a parasitic satellite of SoV. **a**, Extracellular production of SoV in cultures infected with SoV with MOI 100, spanning two SoV infection cycles. **b**, Intracellular replication of SoV during one infection cycle in cultures infected with SoV with MOI 100. **c**, **d**, Intracellular and extracellular concentration of SoV and SoS in cultures infected with SoS, MOI 10 (red) or with a mixture of SoV and SoS, MOI 10, ratio SoV:SoS of 1:1 (grey). **e**, Extracellular concentration of SoS in cultures infected with SoS, MOI 10, at t = 0 hpi (red), complemented with SoV, MOI 10, at 4 hpi (grey). **f**, Extracellular production of SoV in cultures infected with SoV (blue) or with a mixture of SoV and SoS, ratio SoV:SoS of 1:1, showing no difference in SoV production in the presence of SoS. **g**, Extracellular production of SoV in cultures infected with SoV (blue) or with a mixture of SoV and SoS, ratio SoV:SoS of 1:10, showing a decreased SoV production in the presence of SoS. **h**, Extracellular production of SoS in cultures infected with a mixture of SoV and SoS with ratios SoV:SoS of 1:1 or 1:10. For all panels, SoV and SoS concentrations were estimated by measuring SoV and SoS genome copy number concentration by qPCR in culture supernatant (extracellular quantification) or in DNA purified from washed cell pellets (intracellular quantification). For SoS quantification, the qPCR targeted a region in the conserved region of SoS genome. The legend explaining the colors and symbols used throughout panels 4a to 4h is shown at the bottom of the figure, with the quantified genome underlined and the ratio between SoV and SoS indicated for each condition. Squares, SoV quantification; circles, SoS quantification; blue, SoV infection; red, SoS infection; shades of grey, co-infection. Error bars represent the standard deviation of three independent biological replicates. Statistical significance was calculated by performing unpaired t-tests. ns, non-significant; *, p-value<0.05; **, p-value<0.01, ***, p-value<0.001.

To understand to what extent SoS depends on SoV, cultures of *S. tokodaii* were infected either with SoS-enriched preparation (SoS-infection) or with a mixture of SoV and SoS (co-infection). In co-infected cells, both genomes were replicated (Figure 4c). Between 30 minutes and 2 hpi, SoS genome was replicated significantly faster than that of SoV, with doubling times of 17.2 ± 4.7 minutes for SoS genome and 61.7 ± 19.6 minutes for SoV genome, respectively (p = 0.0072). During the following hours, SoV genome doubling time was similar to that of SoS and both reached a plateau at 6 hpi (Supplementary Figure S6). Notably, SoS genome replication, if any, was below the detection limit in SoS-infected *S. tokodaii* cultures (Figure 4c). Consistently, SoS-infected cells did not produce detectable SoS particles, whereas in co-infected cultures both SoV and SoS were produced (Figure 4d). Addition of SoV to SoS-preinfected cells resulted in massive production of SoS particles (Figure 4e), showing that the presence of SoV is necessary and sufficient to induce active replication and production of SoS.

To determine the fitness cost of SoS infection for SoV, we monitored SoV production in cultures infected with SoV alone or co-infected using different SoV to SoS ratios. When cultures were infected with equal amounts of SoV and SoS particles (SoV to SoS 1:1), SoV production was unaffected by the presence of SoS, compared to cultures infected with SoV alone (Figure 4f). However, when *S. tokodaii* cultures were co-infected with a 10-fold excess of SoS (SoV to SoS 1:10), SoV production was significantly reduced (Figure 4g). The difference in SoV production in SoV-infected and co-infected cultures increased with time. Notably, the production of SoS also depended on the SoV to SoS ratio used. In particular, in co-infected cultures inoculated with a constant concentration of SoS, SoS production was higher when less SoV was added (SoV to SoS 1:10) than when equal amounts of SoV and SoS were used (SoV to SoS 1:1) (Figure 4h). These results show that SoS acts as a parasite of SoV, reducing its fitness, but only under particular conditions, revealing a conditional parasitic relationship between the two MGEs.

### Transcriptional landscape of SoV and SoS genes during infection

To understand how SoV and SoS interact at the transcriptional level, we performed RNA sequencing of SoV, SoS and cellular transcripts at different stages of infection. Cultures were either non-infected, infected with SoV, SoS, or co-infected with both, using an MOI 100 and a ratio of SoV to SoS 1:1. Samples were collected at 2, 3, 4 and 6 hpi. Under all conditions, the majority of reads mapped to cellular genes, whereas SoV and SoS gene transcripts amounted to less than 1% of the total transcripts (Supplementary Data 5). In the SoV-infected and co-infected cultures, the proportion of SoV transcripts increased over time, representing ∼0.1% and ∼1% of the total reads at 2 hpi and 6 hpi, respectively. At 2 hpi, SoV transcripts were slightly more abundant in the co-infected cells than in SoV-infected cells. However, as the infection progressed, SoV transcripts became more abundant in cells infected with SoV alone (Figure 5a). The total amount of SoS transcripts remained constant throughout the infections and was approximately twofold higher in SoS-infected cells than in co-infected cells (Figure 5b).

**Figure 5.**
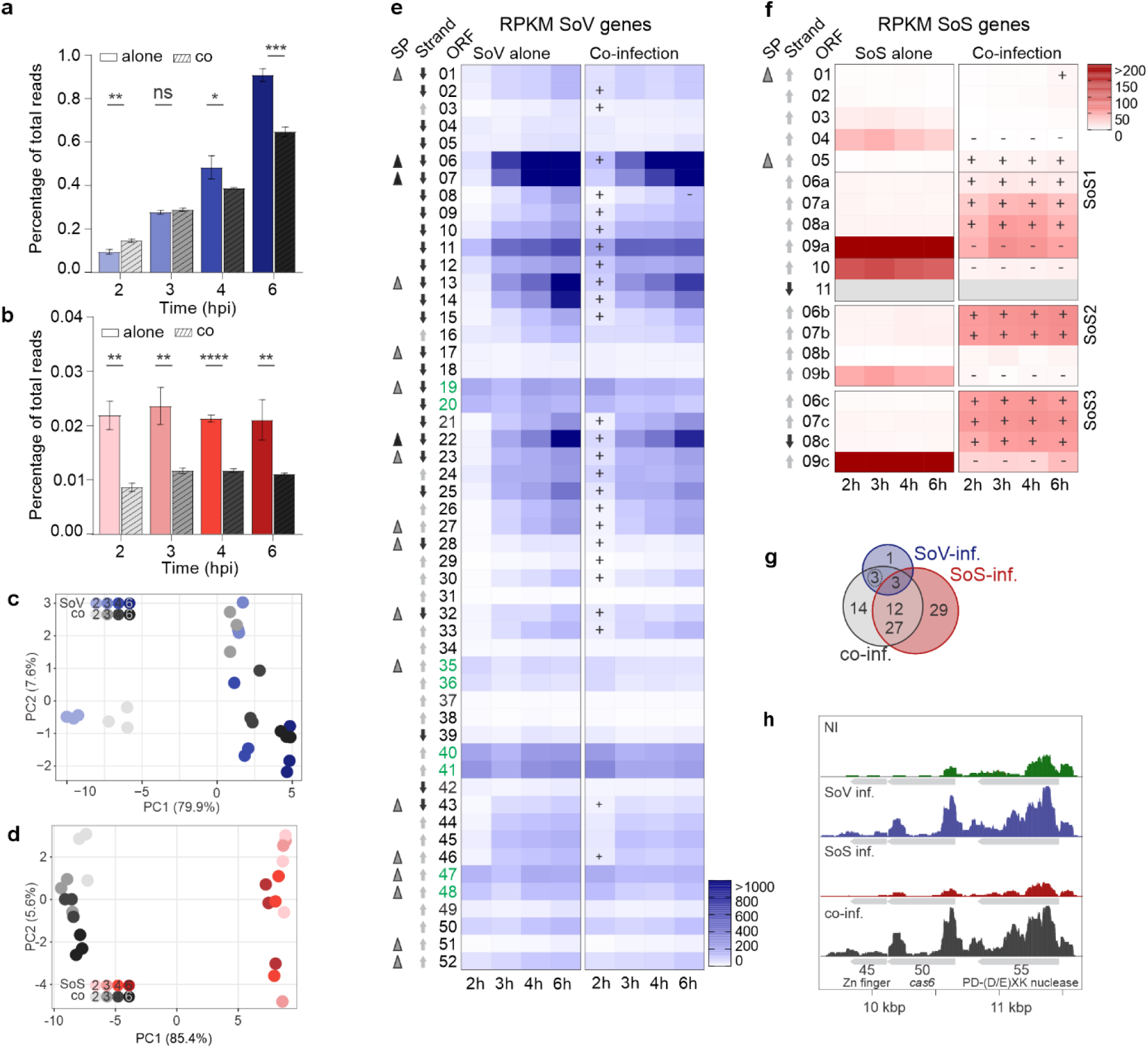
Transcriptomic analysis of the molecular interactions between SoV and SoS. **a**, Percentage of reads mapping to SoV genes in SoV-infected (plain bar) or co-infected (dashed bar) cultures at 2, 3, 4 and 6 hpi. **b**, Percentage of reads mapping to SoS genes in SoS-infected (plain bars) or co-infected (dashed bars) cultures at 2, 3, 4 and 6 hpi. For panels 5a and 5b, bars and error bars represent the average and standard deviation of three biological replicates. Statistical significance was calculated by performing unpaired t-tests. ns, non-significant; *, p-value<0.05; **, p-value<0.01, ***, p-value<0.001. **c**, Principal component analysis of SoV gene expression in SoV-infected (shades of blue) and co-infected cultures (shades of grey). **d**, Principal component analysis of SoS gene expression in SoS-infected (shades of red) and co-infected cultures (shades of grey). For panels 5c and 5d, samples are colored by infection and by timepoint (early timepoints are lighter, later timepoints are darker). Each axis represents a principal component (PC) with the percentage of variance explained by this axis in parentheses. **e**, Heat map showing the relative expression of each SoV open reading frame (ORF) throughout the infection in SoV-infected (left) or co-infected (right) cultures. Black triangles, major structural proteins of SoV virions; grey triangles, minor structural proteins of SoV virions; Strand, DNA strand where the ORF is located. The ORFs numbered in green correspond to early expressed genes. The SoV genes which were significantly upregulated or downregulated in co-infected cells compared to SoV-infected cells at a given timepoint are indicated by + and -, respectively. The plotted values correspond to RPKM (reads per thousand base pair per million reads that mapped to the cellular, SoV or SoS genomes). **f**, Heat map showing the relative expression of each SoS open reading frame (ORF) throughout the infection in SoS-infected (left) or co-infected (right) cultures. Grey triangles, minor structural proteins of SoS particles; Strand, DNA strand where the ORF is located. The heatmap represents the RPKM values of the genes encoded by the dominant variant SoS1 (top), and the genes encoded in the variable region of the variants SoS2 and SoS3 (bottom). The variable region in SoS1 genome is delimited by a rectangle. The SoS genes which were significantly upregulated or downregulated in co-infected cells compared to SoS-infected cells at a given timepoint are indicated by + and -, respectively. The plotted values correspond to RPKM (reads per thousand base pair per million reads that mapped to the cellular, SoV or SoS genomes). For panels 5e and 5f, genes were considered significantly differentially expressed if they had a fold change FC>2 and adjusted p-value < 0.01 (see Methods). **g**, Venn diagram showing the number of cellular genes that were differentially expressed in SoV-infected, SoS-infected, or co-infected cells compared to non-infected cells. The three genes that were differentially expressed in SoV-infected and co-infected cells (circled) are shown in panel 5h. **h**, Coverage of the cellular genomic region with the genes STK_RS00045 (“45”, Zinc-finger C2H2 type domain), STK_RS00050 (“50”, *cas6*), and STK_RS00055 (“55”, a PD-(D/E)XK family nucleaseprotein) in non-infected, SoV-infected, SoS-infected and co-infected samples at 6 hpi. The expression of the three genes increased in the presence of SoV (SoV inf and co-inf), but remained constant in SoS-infected cells, compared to non-infected cells. Non-coding regions preceding the genes STK_RS00050 and STK_RS00055 were also mapped by reads. NI, non-infected; inf., infected.

The principal component analysis (PCA) of SoV gene expression in SoV-infected and co-infected samples revealed that the temporal progression was the major source of transcriptomic variation (PC1, 79.9%; Figure 5c). Whereas SoV transcriptional profiles were similar in the mid-late timepoints (3, 4, 6 hpi) in both SoV-infected and co-infected cells, the early transcriptional program was affected by the presence of SoS. For all time points, SoS samples clustered in the PCA according to the type of infection along the PC1, which accounted for 85.4% of the variance (Figure 5d). Thus, the main factor that shaped SoS transcriptional profile was the presence or absence of SoV, suggesting that the satellite responds to the presence of its helper virus SoV, resulting in differential activation of SoS genes throughout the infection.

The analysis of the transcriptome revealed that all 52 predicted SoV genes were expressed throughout the infection (Supplementary Data 6). SoV genes that reached their maximum level of expression at 2 hpi were considered as early genes, and those with progressively increasing expression levels reaching their maximum between 3-6 hpi were considered as mid-late genes (Supplementary data 7, Supplementary Figure S7). The early genes are arranged in clusters of two genes and are encoded on the same DNA strand (Figure 5e). These genes encode either proteins of unknown function or minor structural proteins (Figure 1c, 1f). The mid-late genes represented the majority of the transcripts. ORFs 6, 7 and 22 coding for the three major structural proteins, were among the most highly transcribed genes, with RPKM_6hpi_ > 1000. In addition, transcripts of the unannotated ORFs 11 and 14 as well as ORF13 encoding a minor structural protein, were also highly abundant (RPKM_6hpi_ > 500). The other genes had substantially lower levels of transcription throughout the infection (RPKM < 500). The overall pattern of SoV gene expression is identical in SoV-infected and in co-infected cells. Yet, although all the early SoV genes had similar levels of expression in co-infected cells, about half of the mid-late genes were upregulated at 2 hpi in the presence of SoS, suggesting an acceleration of the execution of the SoV infection program at the transcriptional level (Supplementary data 9).

The expression of all transcribed SoS genes was stable throughout the experiment, indicating that in the absence of SoV there is no temporal regulation of SoS gene expression (Figure 5f). The most abundant transcripts corresponded to the conserved ORF10 and the orthologous ORFs 9a (SoS1), 9b (SoS2) and 9c (SoS3) encoded by the three SoS variants (Figure 1c, Supplementary Data 8). These SoS genes code for hypothetical proteins that are homologous to the early expressed SoV genes SoV_ORF48 and SoV_ORF47, respectively. SoS_ORF04 (common to all SoS variants), a homolog of the SoV_ORF46, is also actively transcribed. In different SoS variants, the cluster of genes located between the actively transcribed ORF04 and ORFs 9a (SoS1), 9b (SoS2) or 9c (SoS3) is poorly expressed in SoS-infected cells (Figure 1c).

Unexpectedly, the transcriptional profile of SoS genes in co-infected cells was dramatically different. In the presence of SoV, the genes that were highly expressed in SoS-infected cells were downregulated, whereas the genes that were poorly expressed were strongly transcribed (Figure 5f). The most highly expressed SoS genes in co-infected cultures were the SoS genes clustered in the variable region, including the primase-like genes (SoS1_ORF6a and SoS2_ORF6b) and several other unannotated genes. The upregulated SoS genes also included the conserved SoS_ORF05 and SoS_ORF01 that encode putative minor structural proteins of SoS (Figure 1c and 1f).

The effect of SoV infection on the *S. tokodaii* host transcriptome was rather modest, with significant changes in the expression of only seven genes (Figure 5g). In particular, a cluster of three genes (Figure 5h) encoding a C2H2-type zinc-finger protein (STK_RS00045), a PD-(D/E)XK family nuclease (STK_RS00055), and a RAMP (repeat-associated mysterious protein) superfamily Cas6-like protein (STK_RS00050) located in the vicinity of a CRISPR system was strongly upregulated throughout the infections. In both SoV-infected and co-infected cells, the expression of these three genes increased approximately sevenfold at 6 hpi (log₂FC∼2.8) (Supplementary figure S8; Supplementary data 10 and 11). In co-infected cells, the genes STK_RS00045 and STK_RS00055 were upregulated earlier and more strongly than in SoV-infected cells, with expression levels increasing approximately 10.6-fold (log₂FC∼3.4) and 3.5-fold (log₂FC∼1.8) at 2 hpi, respectively. This expression pattern suggests a synergistic effect of SoV and SoS on the cellular response. Notably, SoS alone had no effect on the transcription of these three genes. Although the role of STK_RS00045, STK_RS00050 and STK_RS00055 remains unknown, it is likely that they represent a distinct defense system of *S. tokodaii*. Notably, none of the *cas* genes involved in CRISPR defense were upregulated in SoV-infected cells.

The cellular responses to SoS infection and co-infection were more pronounced than during SoV infection (Figure 5g), with 96 differentially expressed genes (DEGs) belonging to several arCOG categories being identified (Supplementary data 4 and 11). In SoS-infected cells, DEGs included cell cycle related genes such as *cdvB1*, *cdvB2*, *cdvB3*, *segA* and *segB*, as well as genes involved in DNA processing, including *herA, nurA*, *orc1-1* and *orc1-3,* which were transiently downregulated during the mid stage of infection (3-4 hpi). The chromosome segregation gene *segB* (STK_RS12680) and two unannotated genes (STK_RS15180 and STK_RS07635) were differentially expressed in SoV-, SoS- and co-infected cells compared to non-infected cells. Some genes were differentially expressed exclusively, or more strongly, in co-infected cells, suggesting that co-infection might have a synergetic effect on the cellular response. However, half of the DEGs were poorly characterized and unannotated, hindering the interpretation of the SoS-induced changes in the host transcriptome.

## DISCUSSION

Virus satellites have been known for decades, especially in plants where they were extensively studied^30,57–59^. However, the vast genetic and functional diversity of virus satellites as well as their potential roles in manipulating microbial populations have come to light only recently, largely through culture-independent metagenomic approaches^4,60–62^. However, the number of experimentally tractable tripartite satellite-virus-host systems remains limited, especially in archaea, where only two plasmid-like virus satellites, pSSVx and pSSVi, were described in association with spindle-shaped viruses infecting *Saccharolobus* species^13,45^. Here, we present the discovery and characterization of SoV and SoS, a virus-satellite system associated with the thermoacidophilic archaeon *Sulfurisphaera ohwakuensis* 8-2^49^. SoV is only distantly related to the previously classified viruses, whereas SoS is unrelated to any of the previously described satellites. We propose classifying SoV into a new viral family, “*Anankeviridae*”, after Ananke, an astronomical body that orbits around Jupiter, together with a group of irregular satellites that follow a similar orbit^63^. In ancient Greek mythology, Ananke is also the personification of necessity and the mother of the Moirai, three Fates that personify the destiny. Therefore, we propose the name *Moiraisatellitidae* for the family including the SoS-like satellites.

The origin of distinct groups of satellites is an open question. The P4-like satellites of tailed bacteriophages and SRCEs associated with haloarchaeal spindle-shaped viruses have likely evolved from plasmids by gaining the ability to hijack virion morphogenesis modules of the respective helpers. Six of the 11 SoS genes have homologs in SoV, with all shared genes located in the 3’-terminal region of the SoV genome. This pattern is consistent with a model where SoS has evolved from SoV through extensive gene loss. A similar mechanism has been proposed for the origin of the pSSVi satellite from an ancestral spindle-shaped virus^14^. Thus, in parallel to de novo evolution of satellites from plasmids and other types of MGEs, it appears that satellites have repeatedly evolved from genomes of autonomous viruses, emphasizing the diversity of routes towards emergence of hyperparasites.

Mass spectrometry analysis of SoV and SoS particles showed that both are composed of proteins encoded by SoV, demonstrating that SoS hijacks the SoV-encoded structural proteins to produce smaller SoV-like virus particles and is therefore a bona fide satellite nucleic acid. Following SoV and SoS genome replication in co-infected cells, both genomes are packed as protein-coated DNA filaments arranged in a spooled structure within pseudo-spherical virions. Our cryo-EM data and structural modeling suggest that VP1, the major structural protein of SoV and SoS particles, wraps around the linear dsDNA genomes of SoV and SoS, transforming the DNA into A-form. Ovalivirus SEV1, a distant relative of SoV, encodes a homolog of VP1 (SEV1 VP4) and displays a similar overall virion organization, with the DNA likely also being in A-form^51,64^. Structural studies have previously shown that A-form DNA is common in thermoacidophilic and hyperthermophilic archaeal viruses^65^, namely in diverse filamentous viruses of the realm *Adnaviria*^66–70^ and icosahedral virus SPV1^54^. The finding that A-form DNA is also present in SoV and SoS particles, further suggests that this DNA conformation, which until recently was considered not to be common in biological entities, is a general adaptation widely used by thermophilic archaeal viruses, potentially contributing to genome compaction and protection in extreme environments.

Satellites can act as parasites or mutualists of the cognate helper viruses, often with substantial fitness benefits to the host cells, especially in the case of lytic virus infections^71–74^. The impacts of satellites during chronic infections are less understood. Despite using high MOIs to ensure that most cells were infected, we did not detect cell growth inhibition or cell lysis at the population level in infected *S. tokodaii* cultures. Moreover, infected cells displayed a very modest transcriptional response to SoV infection, with only seven genes being differentially expressed during the infection, including a putative 3-gene defense system comprising *cas6* and two other genes (Fig. 5h). Thus, without noticeable effect on the host fitness, the SoV infection can be best characterized as chronic, at least under laboratory conditions, and the relationship between the virus and the host as commensal. Unexpectedly, the cellular response to SoS was more pronounced compared to that of SoV alone, with 96 genes being differentially expressed. Nevertheless, SoS infection also did not have apparent impact on the cell growth either in the presence or absence of SoV. Although we were not able to isolate colonies singly infected by SoS, we hypothesize that in the absence of its helper, SoS persists in the cell population as a vertically transmitted low-copy linear plasmid. Consistently, both SoV and SoS encode primase-like proteins (SoV ORF38 and SoS1 ORF6a) likely implicated in the replication of their linear genomes. A similar mode of persistence has been described for the archaeal satellite pSSVx^45^, and bacterial satellites P4^75^ and pDolos^76^.

A common feature of virus-satellite systems is their ability to undergo transactivation, which is typically mediated by the helper encoded transcription factors that recognize regulatory sequences shared by both helper and satellite^42,77–81^. A similar mechanism appears to govern the SoV-SoS interaction. Transcriptomic analysis revealed that SoS genes that are transcriptionally active in the absence of SoV become repressed upon coinfection. Conversely, a set of 4 (in SoS1 and SoS3) or 3 (in SoS2) genes are specifically upregulated during coinfection with SoV. In SoS1, the activated genes include ORF5 through ORF8, with a putative promoter located in the intergenic region between ORF8 and ORF9. This intergenic region contains a 17 bp sequence (ATCAAAAATAGGGGAAA), which is also present in the intergenic region transcriptionally upstream of ORF30 in the SoV genome. Although the candidate transcription factor remains to be identified, we hypothesize that this motif could play an important role in transactivation of SoS. Notably, SoS does not elicit any negative effect on the transcription of the SoV genes. On the contrary, several SoV genes were expressed earlier and more strongly when SoS was present. A similar pattern was observed for the helper SSV2 gene expression in pSSVi-infected cells^82^. Thus, SoS stimulates rather than rewires the transcriptional program of its helper virus and this appears to be a general strategy used by unrelated satellites.

Our findings suggest that the nature of the relationship between SoV and SoS depends on their relative abundance in the population. In cultures of the native host *S. ohwakuensis* 8-2, SoS was more abundant than SoV both extracellularly (Figure 1b) and intracellularly, as indicated by genome sequencing depths of ∼10× and ∼48×, respectively. Similarly, in infection experiments with *S. tokodaii*, when SoS outnumbered SoV, the production of the helper was dramatically reduced, whereas SoS titer increased. By contrast, when the same MOI of SoV and SoS was used for infection, the satellite did not display a measurable impact on the replication or release of the helper virus. These findings suggest that the interaction between SoS and SoV is abundance-dependent, shifting from a commensal-like relationship, in which SoS benefits without a detectable cost to SoV, to parasitism when SoS becomes relatively abundant. Given that excessive exploitation of the helper under the parasitic regime could lead to extinction of both the helper and eventually the satellite, the conditional exploitation observed for the SoV-SoS system is likely a result of ecological feedback loops that influenced the coexistence and evolutionary trajectories of the two viruses. Although we could not address the impact of the three SoS variants directly due to inability to physically separate them, it is possible that they elicit different impacts on SoV and may change in relative abundance depending on the conditions. Similar context-dependent interactions between satellites and their helpers have been also observed or suggested in eukaryotes and bacteria^71,74,83–85^. Our results extend the generality of this phenomenon to archaea and further emphasize the complexity of virus-host interactions in natural ecosystems.

## METHODS

### Strains and growth conditions

Pre-cultures for all Sulfolobales strains were established by growing 100 μl of cryostock on solid media for 2 days at 76°C, and inoculating the grown spots in rich archaeal medium containing basal salts, 0.2% (wt/vol) tryptone, 0.1% (wt/vol) yeast extract and 0.2% (wt/vol) sucrose (Zillig et al., 1993). Pre-cultures were grown overnight at 76°C and diluted to OD 0.05 for further experiments.

### Isolation of the SoV-infected SoS-cured *S. ohwakuensis* E5 strain

An exponentially growing culture of *S. ohwakuensis* 8-2 was diluted and plated in soft overlay. After ∼8 days at 76°C, grown colonies were picked, cultured in gradually increasing volumes of rich media and cryostocked. One cryostock, E5, was found to be infected by SoV but cured from SoS by PCR. *S. ohwakuensis* E5 was subsequently used for SoV propagation.

### Propagation and purification of SoV and SoS particles

After the removal of cells from >1L of overnight cultures of *S. ohwakuensis* E5 and *S. ohwakuensis* 8-2 by low speed centrifugation (4,000 x g, 20 min, JLA16-250), the VLPs were precipitated using 30.1% (wt/vol) ammonium sulfate (stirring 30 min, 4°C) and pelleted (Beckman JLA16-250, 9,000 rpm, 4°C, 1h). The pellet was resuspended in 20 mM Tris Acetate (TA) and dialyzed twice against 1L of 20 mM TA at 4°C using Spectra/Por Dialysis membrane (MWCO 3.500, Spectrum Laboratories). After dialysis, cesium chloride (CsCl) was added to a final concentration of 45% (wt/vol) and VLPs were purified by isopycnic gradient ultracentrifugation (Beckman SW41, 210,000 x g, 15°C, >16h). The VLP-containing blue opalescent band was collected and CsCl was removed by dialysis on a 0.025 μm MCE membrane (MF-Millipore™). For SoS enrichment, the mixed SoV and SoS VLPs obtained from *S. ohwakuensis* 8-2 cultures were further purified by rate-zonal sucrose gradient. Briefly, the purified VLPs were loaded on top of a continuous 5-20% sucrose (Gradient Master 108, Biocomp) and ultracentrifuged (Beckman SW41, 98,500 x g, 15°C, 30 min). The higher opalescent band was collected, diluted in 20 mM TA and VLPs were pelleted (Beckman SW41, 210,000 x g, 2h, 15°C) and resuspended in 200 μl of 20 mM TA.

### Characterization of virus-like particles

#### Transmission electron microscopy (TEM)

For negative-staining TEM analysis, 10 μl of the samples were applied to carbon-coated copper grids, negatively stained with 2% uranyl acetate (wt/vol) and imaged with the transmission electron microscope FEI Spirit Tecnai Biotwin operated at 120 kV.

#### NanoFCM

The size distribution of VLPs was determined by flow cytometry (NanoFCM, Inc., Xiamen, China). The instrument was aligned and calibrated using 0.25 μm Fluorescent Silica Microspheres. Silica Nanosphere Cocktail (S16M-Exo) was used as a size standard (NanoFCM, Inc.; range 68-155 nm). Data was analyzed using the NanoFCM software (NanoFCM Profession V2.0). All samples were diluted in 0.02 μm filtered 20 mM TA to ensure particle count in the range of 2,000 and 12,000 events/min and events were recorded for 60s.

#### Mass spectrometry and data analysis

The protein content of CsCl-purified SoV particles and CsCl-purified sucrose-enriched SoS particles were denatured in 1% SDS prior to cysteine reduction with TCEP 5 mM (Sigma-Aldrich, 646547) and alkylation with iodoacetamide 20 mM (Sigma-Aldrich, I114). On-bead SP3 protein digestion and subsequent peptide desalting were performed as described previously^86^. nLC-MS data were acquired at the Institut Pasteur proteomics platform (Paris, France) as described previously^86^, using a C18 column coupled to an Orbitrap system (Thermo Fisher Scientific). DDA acquisition files were analyzed by searching against the annotated SoV and SoS proteomes using MaxQuant software, version 2.4.14.0. Parameters were set as described in ref^87^. The mass spectrometry proteomics data have been deposited to the ProteomeXchange Consortium via the PRIDE^88^ partner repository with the dataset identifier PXD-XXXX.

#### Intracellular DNA content sequencing

DNA from an exponentially growing *S. ohwakuensis* 8-2 culture was extracted and sequenced as described elsewhere^49^. Briefly, cells were lysed using 1:1 TEN:TENST solutions (TEN: 10mM Tris/HCl 1mM EDTA 150mM NaCl, TENST: TEN with 0.12% triton X-100 and 1.6% sarcosine). DNA was isolated with phenol/chloroform/isoamyl alcohol (25:24:1 vol/vol) and ethanol precipitated. Purified DNA was sequenced with both long reads, obtained using the Oxford Nanopore GridION with SQK-LSK 109 libraries with a target of 20X long reads, and the short reads Illumina MiniSeq system with Illumina TruSeq™ DNA PCR-Free Low Throughput Library Prep Kit and a target of 100X reads PE150.

#### Genome annotation

The contigs were assembled using SPAdes^89^ and annotated using PROKKA^90^. For non-chromosomal contigs, ORFs were predicted that are larger than 35 codons NCBI ORFfinder. The *in silico* translated protein sequences were used as queries to search for homologs in the non redundant clustered database (complete and filtered for viruses, taxid:10239), with PSI-BLAST^50^ with an upper threshold E-value of 0.001 at National Center for Biotechnology Information (NCBI). Distant homologs were searched for using HHpred^52^ against the protein databases PDB (Protein Data Bank), PFAM (Database of Protein Families^91^), UniProt Swiss-Prot viral database^92^ and PHROGs (prokaryotic viruses database^93^. Transmembrane domains were searched for using TMHMM^94^. Inverted repeats were searched for using UniproUGENE^95^. Structures of SoV and SoS hypothetical proteins were predicted using AlphaFold 3^96^ and structural homologs were searched for using FoldSeek for the AF predictions that had pTM>0.7^97^. Pair-wise genomic comparison was visualized using CAGECAT clinker^98,99^ with a BLASTp identity threshold of 30%. Assembly paths for SoS genome were visualized using Bandage^100^.

#### VLP-contained DNA sequencing

A mixture of SoV and SoS CsCl-purified from an *S. ohwakuensis* 8-2 culture was treated with 0.5% (wt/vol) SDS and 0.2 mg/ml proteinase K for 1h at 55°C. DNA was isolated with phenol/chloroform/isoamyl alcohol (25:24:1 vol/vol) and ethanol-precipitated. DNA was sequenced using the Illumina MiniSeq system with Illumina TruSeq PCR-Free libraries.

### Cryo-EM imaging and analysis of SoV and SoS viruses

Glow-discharged lacey carbon grids were coated with a layer of graphene oxide and used for the cryo-EM. Fresh SoV and SoS virus suspension (3 µL) was applied to the prepared grids, followed by blotting and plunge-freezing in liquid ethane using a Vitrobot Mark IV (Thermo Fisher Scientific). Initial grid quality, ice thickness, and particle distribution were evaluated by screening grids on a Glacios transmission electron microscope (ThermoFisher Scientific). Cryo-electron microscopy data were collected on a Titan Krios transmission electron microscope operated at 300 kV (ThermoFisher Scientific) at a calibrated pixel size of 1.08 Å/pixel housed at Molecular Electron Microscopy Core (MEMC) at University of Virginia (UVA). A total of 2,088 movies were acquired, with a total electron dose of ∼50 e⁻/Å² distributed over 40 dose-fractionated frames per movie. The collected movies were subjected to beam-induced motion correction and contrast transfer function (CTF) estimation in cryoSPARC^101^. Following motion correction and CTF processing, viral particles were manually picked and subsequently analyzed using Relion^102^ and EMAN23^103^ to characterize particle morphology, including particle shape and size, as well as genome-packing features. Power spectra were generated using SPIDER^104^.

### Cryo-EM of nucleoprotein filaments

#### Grid Preparation and Data Collection

After prolonged incubation of SoV and SoS viruses at 4°C, which induced the breakage of viral particles and the release of nucleoprotein filaments, ∼3 µL aliquots of the virus suspension were applied to glow-discharged Lacey carbon grids, blotted, and plunge-frozen in liquid ethane using a Leica EM GP2 plunge freezer. Following the grid screening on Glacios microscope, the high-resolution data were collected from the selected grid on a Titan Krios transmission electron microscope at MEMC, UVA. Total 9,014 movies were recorded in dose-fractionated mode (40 frames per movie) using a direct electron detector at a calibrated pixel size of 0.833 Å/pix, with a total accumulated dose of 50 e⁻/Å² per movie.

#### Data Processing

All movies were imported into cryoSPARC^101^ for motion correction, patch CTF estimation, and automated particle picking (Supplementary Figure S9). Extracted particles underwent multiple iterative rounds of 2D classification to discard ice contamination, aggregates, and poorly aligned particles. Particles in well-resolved 2D classes were selected and combined to generate an initial ab initio 3D reference model, followed by homogeneous refinement. The particle stack was then subjected to 3D variability analysis to separate straight segments as Cluster 1 comprising 19,305 particles (Figure S9). Since all our attempts to find symmetry parameters failed, particles in this cluster were subjected to Helix refinement without imposing any symmetry to produce the final ∼8Å resolution reconstruction.

#### SoV and SoS DNA quantification by qPCR

For accurate virus quantification, the pH of VLP-containing virus stock or culture supernatant was adjusted to 12.5 with 0.1 and 0.25% (wt/vol) sodium hydroxide, respectively (see Supplementary Note 1 and Supplementary Figure S10) and diluted 1:3 in water. Samples were analyzed in technical triplicate by fluorescence-based quantitative PCR (qPCR) with Luna Universal qPCR Master Mix (New England BioLabs) using a CFX Opus 384 Real-Time PCR system (Bio-Rad). Standard plasmids containing the same amplified sequence as those in SoV and SoS genomes were constructed using the TOPO™ TA™ cloning kit (Invitrogen), amplified in *E. coli* and purified by miniprep using the NucleoSpin Plasmid Kit (Macherey-Nagel). Serial dilutions of the standard plasmids ranging from 10^8^ to 10^2^ copies per ul were used to establish a standard curve for each qPCR plate and water was used as a negative control. For SoS, the targeted region was common to all three variants, therefore quantifying the whole SoS-population regardless of the relative abundance of each variant. The qPCR data was analyzed under the Bio-Rad CFX Maestro 2.3 software (version 5.3.022.1030, Bio-Rad Laboratories).

#### Intracellular SoV and SoS DNA quantification

The DNA content of the cells was extracted as described before. A fixed amount of a control plasmid was added prior to the phenol-chloroform extraction and used to normalize the final qPCR results by the yield of DNA recovery in each sample. The extracted DNA was quantified by qPCR as described before.

#### Host range

Exponentially growing cultures of *Sulfurisphaera ohwakuensis* 8-2, *Sulfurisphaera ohwakuensis* TA-1, *Sulfurisphaera tokodaii*, *Sulfurisphaera javensis*, *Saccharolobus shibatae* S38A, *Saccharolobus solfataricus* P2, *Saccharolobus islandicus* REY15A, *Sulfolobus acidocaldarius* and *Metallosphaera sedula* were infected with a mixture of SoV and SoS, in triplicate. After 1 hour of infection, cells were washed from unbound VLPs and boiled for 20 minutes at 95°C. Viral genome presence was analyzed by PCR.

#### Dynamics of SoV and SoS infection

SoV and SoS infection dynamics were investigated in the naive host *S. tokodaii.* Briefly, exponentially growing cultures of *S. tokodaii* were infected with an estimated MOI of 10 to 100 based on qPCR measurements, using SoV, SoS, or a 1:1 mixture of both. Infections were carried out with MOI 100 to ensure all cells were infected or MOI 10 to minimize the carry over of residual SoV viruses contained in the SoS-enriched stock in the SoS-infection, when relevant. Samples were collected at regular intervals. After low speed centrifugation (11,000 x g, 1 min), the cell-free supernatant was transferred to a fresh tube for extracellular quantification of SoV and SoS, and cells were pelleted from 1 ml of culture for intracellular quantification. SoV and SoS were quantified by qPCR as described before.

#### RNA extraction and sequencing

Total RNA was extracted from triplicates of *S. tokodaii* SoV-, SoS-, co- and non-infected cultures at 2, 3, 4 and 6 hpi, as described before^105^. Briefly, total RNA was extracted using TRI reagent (Sigma-Aldrich) and treated with DNase (TURBO DNA-free kit, Invitrogen). Total RNA was further purified using RNeasy Mini Kit (Qiagen). RNA was quantified with a Qubit Flurometer (ThermoScientific) and quality was assessed using BioAnalyzer. Libraries for RNA sequencing were prepared using the Illumina® Stranded Total RNA Prep, Ligation with Ribo-Zero Plus kit with custom ribodepletion. All samples were amplified by PCR and purified with two rounds of AMPure beads (Beckman Coulter) to remove small fragments. Libraries were validated using the Qubit Fluorometer and the Fragment Analyzer (Agilent). Sequencing was performed using the NextSeq 2000 Illumina Sequencer with a target of 30 to 40 million reads per sample. The obtained reads were mapped against the host reference *S. tokodaii* str7 (NC_003106.2), SoV, SoS1, SoS2 and SoS3 genomes using Bowtie-2 with default parameters^106^. Because of the highly variable efficiency of ribodepletion, the reads mapped to the 16S rRNA were removed from the dataset for further analysis.

#### Differential gene expression analysis

The number of reads per gene was counted using featureCounts with default parameters^107^. Data was then processed using R and the EdgeR library^108^. The number of reads per gene was normalized by calculating the reads per kilobase of transcript per million reads (RPKM). The data was filtered to eliminate genes that did not reach RPKM>1 in >3 samples. The reads were normalized using the TMM method^109^. The fold change of SoV, SoS and host genes was calculated as described before^105^. The logarithmic fold change in base two (log_2_FC) corresponds to the logarithmic average of one group subtracted to the logarithmic average of the other group, with the following pairwise comparisons: co-infected vs. SoV-infected for SoV genes, co-infected vs. SoS-infected for SoS genes, and SoV-, SoS-, co-infected vs. non-infected for cellular genes. The data was fitted to a linear model to calculate the statistical significance using the limma package and *p* values were adjusted using the Benjamini-Hochberg method. Genes were considered differentially expressed if |log_2_FC| > 1 (FC ± 2) with adjusted p-value < 0.01.

## DATA AVAILABILITY

The intracellular genome sequencing long and short reads were deposited in European Nucleotide Archive under the accession numbers PRJEB129576^49^). The assembled genomes of SoV, SoS1, SoS2 and SoS3 were deposited to GenBank under the accession numbers QB219154, QB219155, QB219156, QB219157. The RNAseq data was deposited to the European Nucleotide Archive under the accession number PRJEB129575. The mass spectrometry proteomics data have been deposited to the ProteomeXchange Consortium via the PRIDE^88^ partner repository with the dataset identifier PXD-XXXX.

## ACKNOWLEDGEMENTS

This work was supported by Agence Nationale de la Recherche (grant ANR-22-CE02-0003, project FUNVESI) to VC-K. For sequencing, we thank E. Turc, L. Lemée, Azimdine Habib and Marc Monot from the Biomics Platform, C2RT, Institut Pasteur, Paris, France, supported by France Génomique (ANR-10-INBS-09) and IBISA. For proteomics, we thank Thibaut Douché and Mariette Matondo from the Proteomics platform, Institut Pasteur, Paris, France. We also acknowledge the help of Pierre-Henri Commere and the Flow Cytometry platform at Institut Pasteur. We also acknowledge the Ultrastructural BioImaging (UTechS UBI) unit of Institut Pasteur for access to electron microscope. We thank S. Medvedeva and M. Gomez-Raya-Vilanova for insightful discussions. EHE was supported by NIH GM122510. We thank the University of Virginia Molecular Electron Microscopy Core, supported by NIH grants G20-RR31199, SIG S10-RR025067, and U24-GM116790, for providing access to cryo-EM instrumentation and facilities used for data collection.

