## Supplementary information for "An archaeal satellite is a conditional parasite of a thermoacidophilic virus with A-form DNA"


#### SUPPLEMENTARY NOTES

##### Supplementary Note 1: SoS variants

The genomes of the three SoS variants are more than twice shorter than the smallest Sulfolobales virus sequenced genome. The three SoS variants contain the same, 485 bp long ITRs node, which is linked at the 5' end of the genome to a 2.2 kb long node, and at the 3' end of the genome to a 1 kb long node. Therefore, the three SoS paths are identical on the two extremities of the SoS genomes, which include the ORFs numbered SoS_ORF01 to SoS_ORF06 and SoS_ORF11 to SoS_ORF13. The gap between the ORFs SoS_ORF06 and SoS_ORF11 can be filled via three paths that alternatively combine two or three nodes out of five possible, and that contain four to five predicted ORFs. SoS1_ORF09a is present in both SoS1 and SoS2, but is absent in SoS3, and SoS1_ORF12a is present in both SoS1 and SoS3 but is absent in SoS2. Each of the three SoS1, SoS2 and SoS3 encode for two or three unique ORFs. The three SoS variants encode an ORF that is homologous to SoV_ORF52, with E-values equal to 2e-36 (SoS3_ORF10c), 4e-4 (SoS2_ORF10b) and 3.3e-2 (SoS1_ORF10a), but do not display significant sequence similarity with each other. Some SoS ORFs have sequence similarity with their consecutive ORF, e.g., SoS1_ORF10a and SoS1_ORF11a (Id = 28%, E-value = 2e-20) or SoS3_ORF09c and SoS03_ORF10c (Id = 27.5%, E-value = 1.8e-2), suggesting that some duplication event occurred before diversification of gene functions. Significant similarity between two consecutive ORFs was only detected in the variable region of SoS genomes.

#### Supplementary Note 2: Separation of SoV and SoS

To characterize SoV and SoS, we aimed at separating SoV and SoS particles. Colonies of the native host *S. ohwakuensis* 8-2 were grown on solid media and screened to obtain the strain E5, infected by SoV but cured from SoS. *S. ohwakuensis* E5 was grown in liquid cultures and VLPs contained in the supernatant were purified by isopycnic centrifugation, as described before. The same opalescent bands were obtained as for VLPs purified from *S. ohwakuensis* 8-2 supernatant. PCR analysis and nanoflow cytometry confirmed that the higher opalescent band (1.29 ± 0.03 g/mL) contained SoV, but was devoid of SoS (Fig. 1d, Fig. 1e). The same approach for SoS isolation, i.e. attempts to isolate SoS-infected but SoV-cured *S. ohwakuensis* 8-2 colonies, was unsuccessful. Sucrose rate-zonal gradient centrifugation, which separates particles based on their size, was used to prepare stocks specifically enriched in SoS. The sucrose gradient resulted in two opalescent bands, at approximately one third from the top and one third from the bottom of the tube. The higher band was enriched in SoS and contained 10 to 100 times more SoS than SoV, as demonstrated by qPCR analysis. The lower band primarily contained SoV, and was the only band observed when running the CsCl purified SoV produced by the strain E5 (Supplementary Figure S1b, S1c, S1d).

#### Supplementary Note 3: Infections using an MOI of 100

It is typically considered that in infections that use an MOI of 10, all cells are infected. However, the infection of *S. tokodaii* with SoV or with SoV and SoS using MOIs of 10 resulted in a ratio of intracellular SoV genome per cell of less than 0.1 (Supplementary Figure S5). The ratio of intracellular SoV genome per cell reached approximately 1-2 when using an MOI of 100. The discrepancy between the MOI used and the observed intracellular ratio of virus per cell could be explained by two hypothesis: (i) only a fraction of SoV and SoS are infectious, or (ii) only a fraction of the cells are susceptible to infection, and there is limited number of SoV or SoS that can infect the same host cell. In order to characterize the infection cycle and the interactions of SoV and SoS, we infected *S. tokodaii* cultures using either MOI 10 or MOI 100, depending on the hypothesis tested.

#### Supplementary Note 4: Treatment of the VLPs with NaOH prior to qPCR reaction.

Before measuring the SoV and SoS abundance by qPCR, the virus particles were treated with sodium hydroxide (see methods). As observed in Supplementary Figure S10, the concentration of the treated plasmid remained constant in both conditions, showing that the qPCR reaction is stable albeit the high concentration of sodium hydroxide, while the concentration of SoV increased before reaching saturation. We hypothesize that this corresponds to the gradual disassembly of the nucleoprotein filaments at basic pH, making DNA free and accessible for the qPCR reaction, until all nucleoprotein filaments have been disassembled (pH>12). Consistently, we observed on the 2D class average of unpacked nucleoprotein filaments that the interactions between spooled regions of the nucleoprotein filament could persist even when the particle integrity was compromised (Fig. 2f), hence rendering SoV and SoS genomes hardly accessible for polymerization in the qPCR reaction without a chemical treatment that disrupts the nucleoprotein filament.

### SUPPLEMENTARY FIGURES

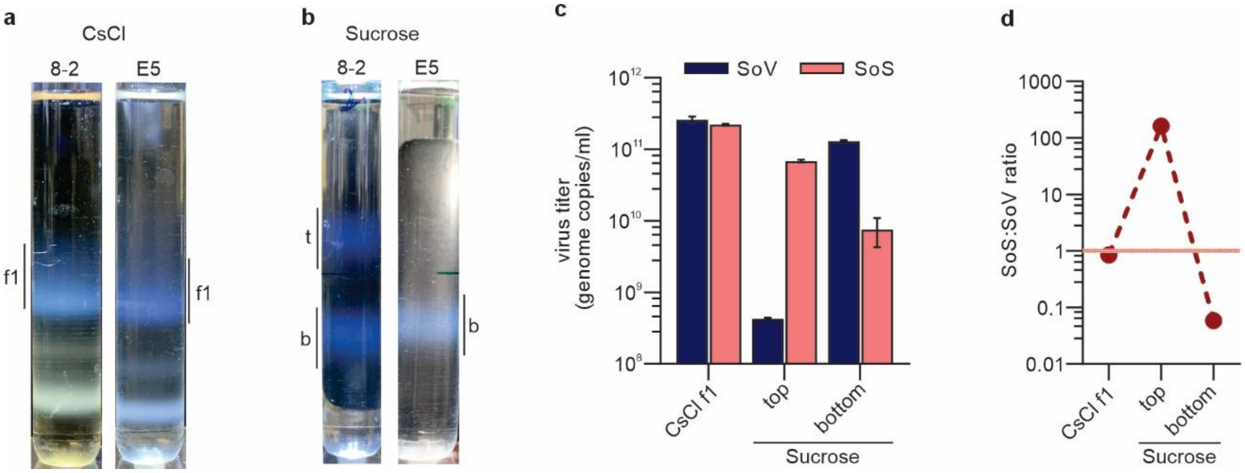


**Supplementary Figure S1. Purification of SoV and SoS. a**, Opalescent band formed by SoV and SoS particles (8-2, left) or by SoV particles (E5, right) in cesium chloride density gradient. The particles equilibrate at 1.27 ± 0.01 g/mL. **b**, Opalescent bands formed by SoV and SoS in sucrose rate-zonal gradients. SoS is most enriched in the top (t) fraction, while SoV is most enriched in the bottom (b) fraction. Only one band corresponding to SoV particles is visible for the purification of particles produced by E5. **c**, Concentration of SoV and SoS following cesium chloride isopycnic centrifugation (CsCl f1) or sucrose rate zonal centrifugation (Sucrose, top and bottom), measured by qPCR. The purified virus-like particles (VLPs) originate from a culture of 8-2, chronically infected bt both SoV and SoS. **d**, Ratio of SoS to SoV in the corresponding VLPs fractions, revealing a 100-fold enrichment of SoS versus SoV in the top band obtained after sucrose gradient.

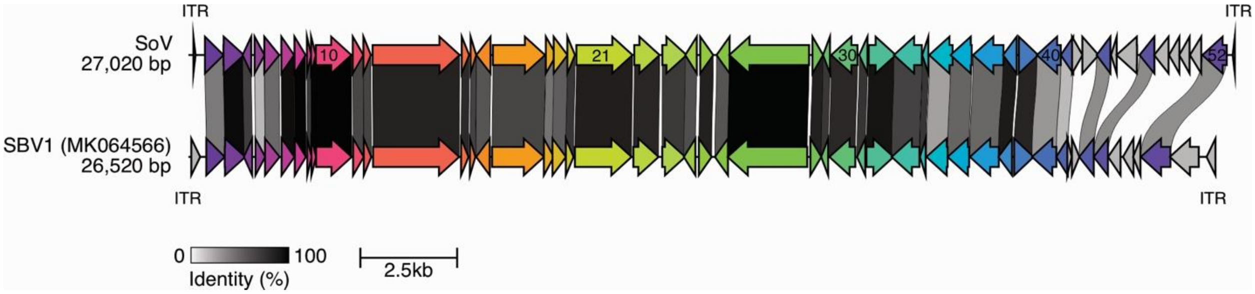


**Supplementary Figure S2. Alignment of SoV and SBV1 genomes.** SoV and SBV1 genomes were aligned and visualized using clinker[1]. Open reading frames (ORFs) are represented by arrows indicating the orientation of transcription. Homologous ORFs are connected by a grey link indicating the percentage of protein sequence identity. ITR, Inverted terminal repeats.

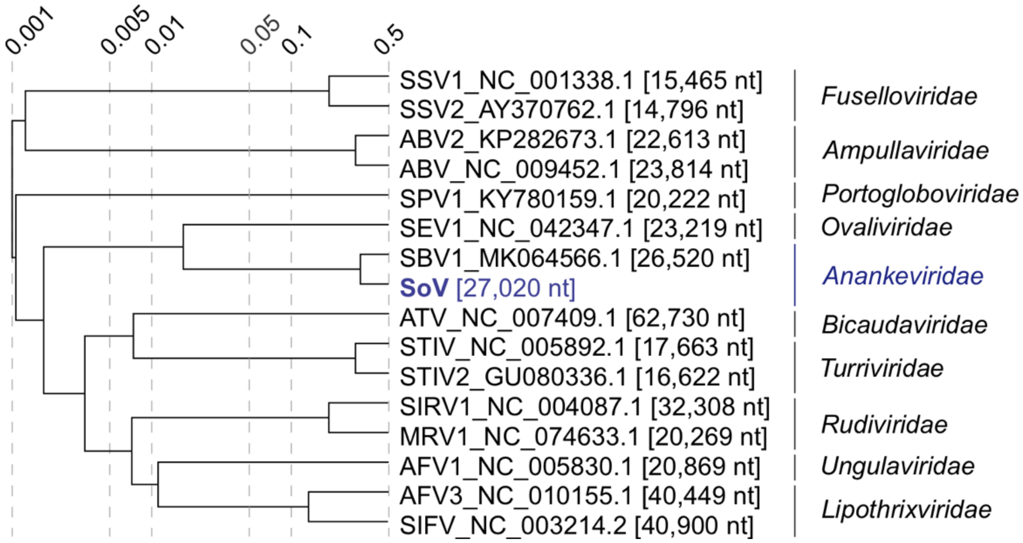


**Supplementary Figure S3. Phylogenomic tree showing that SoV is the first isolated member of a proposed new virus family, *Anankeviridae*.** The phylogenomic tree shows genome wise comparison of SoV and other archaeal viruses, with one to two representative virus per virus family infecting Sulfolobales archaea. Sulfolobales Beppu Virus 1 (SBV1), a virus recently discovered by metagenomic analysis[2], belongs to the same family as SoV, while Sulfolobus Ellipsoid Virus 1 (SEV1) is the closest isolated relative of SoV[3]. The tree was made with VipTree[4], using BIONJ based on genomic distance matrix. The tree is mid-point rooted, and branch lenth for family level demarcation is around 0.05.

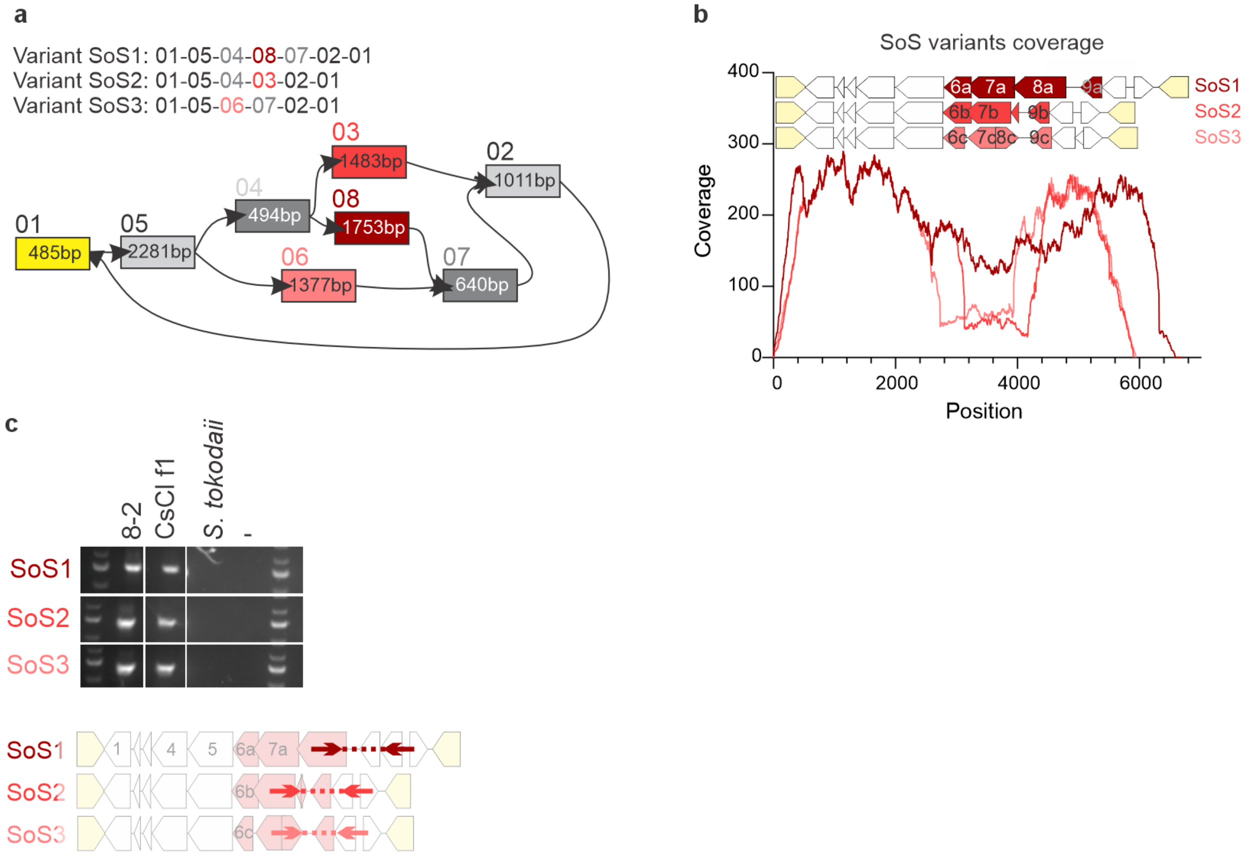


**Supplementary Figure S4. Three genomic variants co-exist in the SoS population.** **a**, SPAdes assembly graph of SoS genome showing the existence of three different paths to assemble SoS genome. The three SoS genomic variants have the same genome extremities, that start and end with the yellow 485 bp long node, corresponding to the terminal inverted repeats of SoS genome. All three variants also contain the nodes 05 (2281 bp) and 02 (1011 bp) at the beginning and at the end of their genomes, respectively, but they vary in the genomic region located between these two nodes. **b,** Coverage of the three SoS variants in DNA purified from SoV and SoS particles, showing that SoS1 is the dominant variant with a coverage of ~140 in SoS1 unique region, while SoS2 and SoS3 unique regions have coverages of 75 and 60, respectively (coverage averaged between positions 2900 and 3800). **c,** PCR analysis of an 8-2 culture and of purified SoS particles (CsCl f1) detecting the three SoS variants, while the SoS-free *S. tokodaii* is negative for all three variants. A schematic of SoS variants showing the localization of the primers used to identify the three variants is shown below. For each variant, one primer annealed with a region that is unique to that variant, and the other primer annealed with the conserved end of SoS genome.

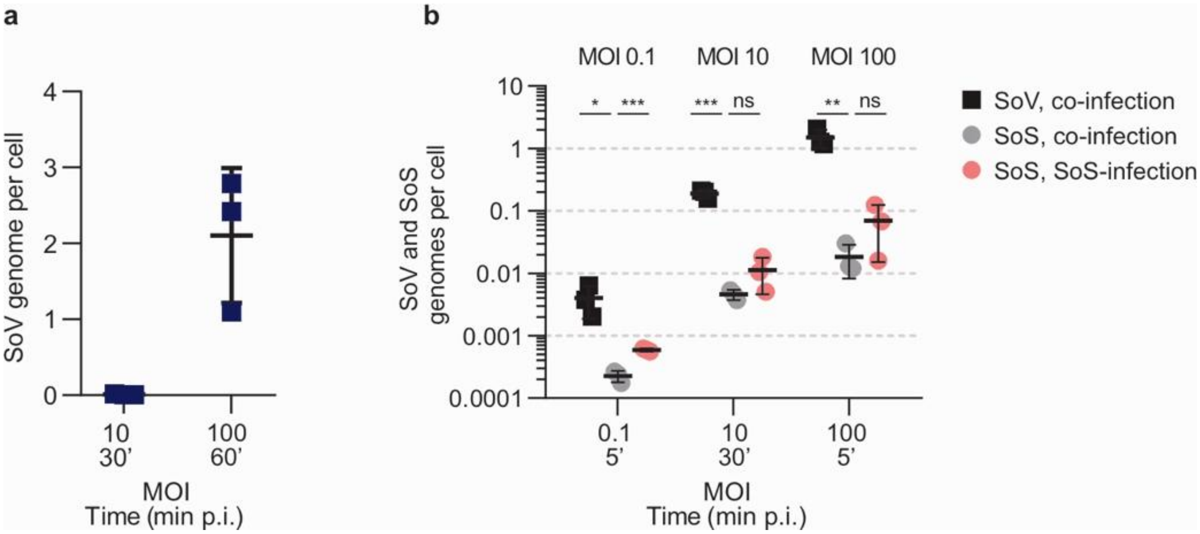


**Supplementary Figure S5. SoV and SoS adsorption at various MOIs.** **a**, Number of SoV genome per *S. tokodaii* cell, following 30 min or 60 min of infection with MOI 10 or with MOI 100, revealing that MOI 10 is not sufficient to obtain an infection with an average of 1 virus per cell. **b**, Number of SoV and SoS genomes per *S. tokodaii* cell following infection with SoV and SoS (co-infection) or with SoS alone (SoS-infection) with MOI 0.1, 10 or 100. Despite a ratio of 1:1 SoV:SoS, the intracellular concentration of SoV genome is significantly higher than SoS genome in all conditions, while there is slightly more intracellular SoS genome in SoS-infected cells than in co-infected cells, suggesting that SoS competes poorly with SoV for adsorption and/or genome delivery into the cells and/or early genome replication. Error bars represent the standard deviation of three independent biological replicates. Statistical significance was calculated by performing unpaired t-tests. ns, non-significant; *, p-value$<0.05$; **, p-value$<0.01$, ***, p-value$<0.001$.

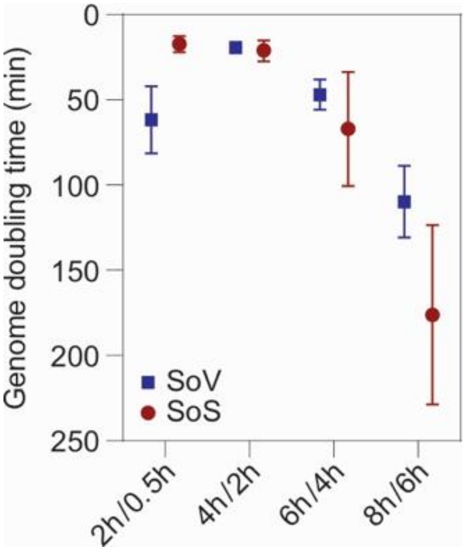


**Supplementary Figure S6. Doubling time of SoV and SoS genomes during one infection cycle in co-infected *S. tokodaii cells***. Genome doubling time was calculated based on the concentration of intracellular SoV or SoS genome in two consecutive timepoints, as measured by qPCR. The genome doubling time of SoV and SoS are the highest before 4 hpi, with SoS genome replicating faster than SoV genome in the early timepoints. Error bars represent the standard deviation of three independent biological replicates.

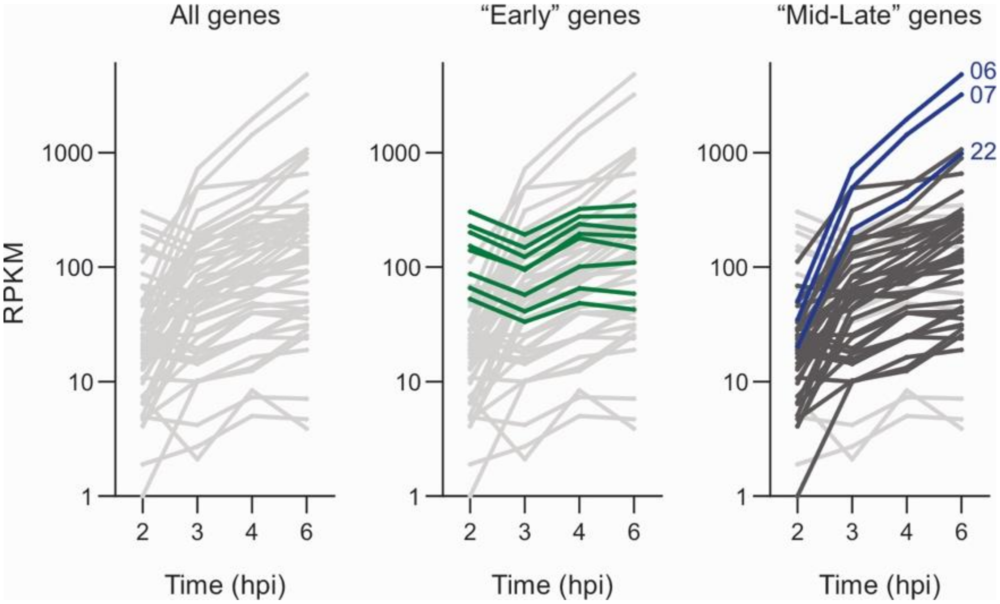


**Supplementary Figure S7. Early and mid-late SoV genes.** Expression of SoV genes throughout one infection cycle in SoV-infected cells. In green are highlighted the early genes (middle panel), and in dark grey - mid-late genes (right panel). The three blue curves correspond to the expression of the ORFs 06, 07 and 22, encoding the major structural proteins of SoV (right panel). RPKM, Reads Per Kilobase per Million reads; hpi, hours post-infection.

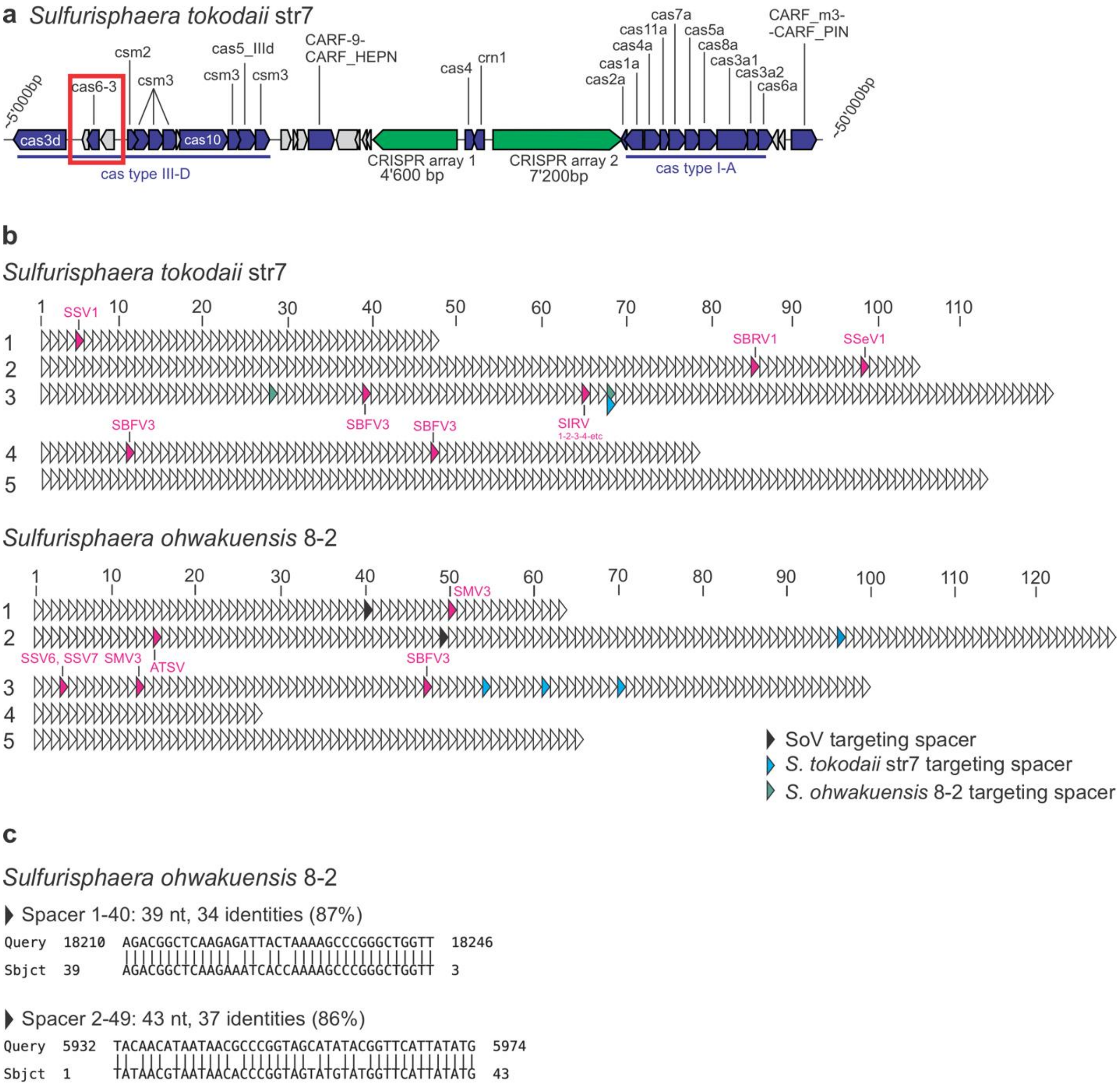


**Supplementary Figure S8. CRISPR systems of *S. tokodaii* and *S. ohwakuensis* 8-2.** **a**, Genomic neighbourhood of the cluster of three genes STK_RS00045, STK_RS00050 and STK_RS00055 in *S. tokodaii* genome (red box). CRISPR systems were identified using PADLOC[5]. **b**, CRISPR spacers encoded in the five CRISPR arrays of *S. tokodaii* str7 (top) and *S. ohwakuensis* 8-2 (bottom). White, targeting unidentified genomes; pink, targeting identified archaeal virus; blue or green, targeting *S. tokodaii* or *S. ohwakuensis* 8-2 genome. Three spacers present in *S. ohwakuensis* 8-2 target SoV genome. Protospacer search was perfomed using blastn algorithm with word_size 7 and minimal e-value 0.001, as described previously[6]. Sequence hits were considered as spacer targets only if the overall identity of the spacer was >85%. **c**, Sequence alignment of the two *S. ohwakuensis* 8-2 spacers and their protospacer in SoV genome.

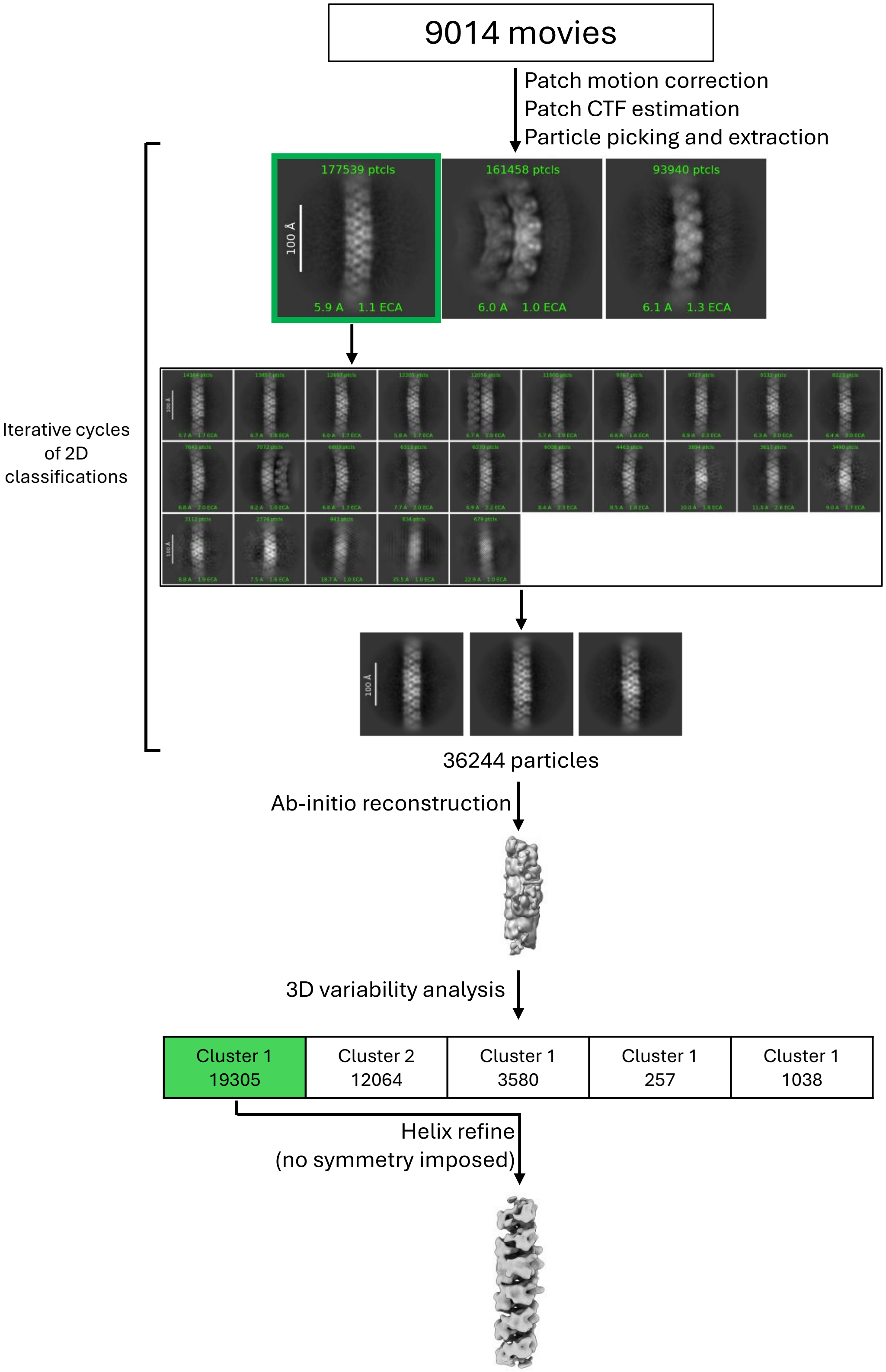


**Supplementary Figure S9. Cryo-EM data processing workflow used for the reconstruction of the nucleoprotein filament of SoV and SoS**.

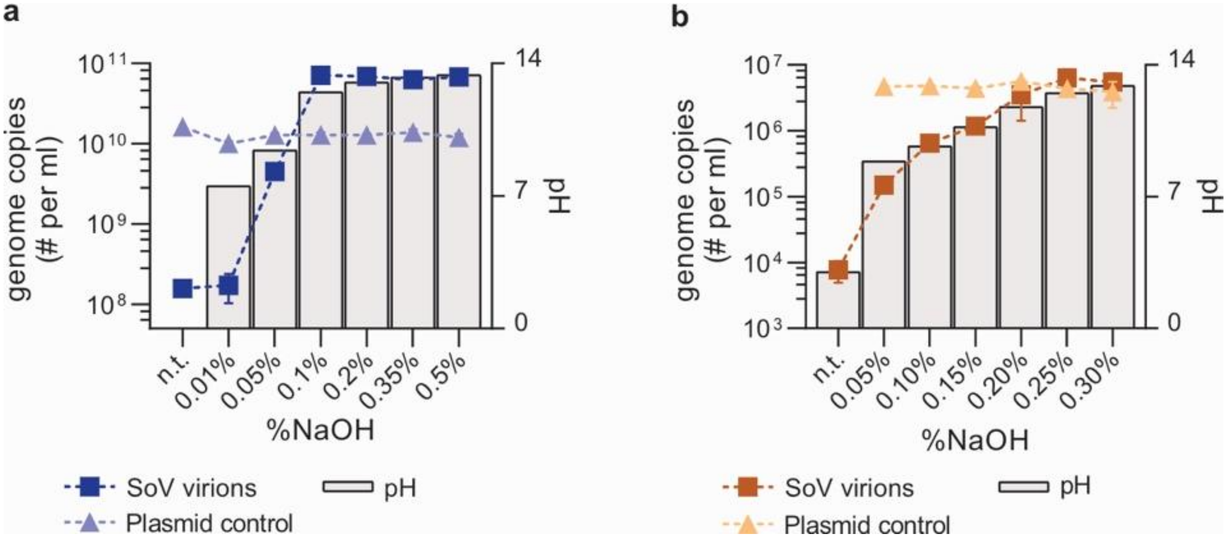


**Supplementary Figure S10. Treatment of SoV genome with sodium hydroxide prior to qPCR reaction.** qPCR measurement of SoV or a plasmid control concentrations following treatment with various concentrations of sodium hydroxide, and corresponding pH, in **a**, 20 mM tris acetate and in **b**, media used for the growth of *Sulfurisphaera* species in this study. The concentration of the treated plasmid remained constant in both conditions, showing that the qPCR reaction is stable albeit the high concentration of sodium hydroxide, whereas the concentration of SoV increased before reaching saturation. We hypothesize that this corresponds to the gradual disassembly of the nucleoprotein filaments at basic pH, making DNA free and accessible for the qPCR reaction, until all nucleoprotein filaments have been disassembled (pH>12). Error bars represent the standard deviation of three independent replicates.

### Supplementary Tables

**Supplementary Table 1: Primers used in this study**

| Primer name | Primer use | Primer sequence |
| --- | --- | --- |
| SoV_fwd | TA cloning & detection | TCGAGTAAGTACAACCGGC |
| SoV_rev | TA cloning & detection | CAATGCCCAAACCTACACG |
| SoV_qPCR_fwd | qPCR | CCGGTGTAGGAGTAGGAGGA |
| SoV_qPCR_rev | qPCR | CCCGTGCCTAATCAGACACC |
| SoS_fwd | TA cloning & detection | ACCATCATCATGTATTGCCGT |
| SoS_rev | TA cloning & detection | GTTGATGACGTTAACACCAGTC |
| SoS_qPCR_fwd | qPCR | CAAGGCTAAGAGGTTAACGGGT |
| SoS_qPCR_rev | qPCR | GGTGGGAGTAGGTGGGTGTA |
| SoS1_fwd | Detection of SoS paths | ACCTTCTACCAGCCATACCA |
| SoS2_fwd | Detection of SoS paths | AGTACTACAGCACCGCCTTT |
| SoS3_fwd | Detection of SoS paths | ACTCCTTCACTTTCTCCACGT |
| SoS_paths_rev | Detection of SoS paths | CGGCATCATCAGTTACGAGC |

### Supplementary Data

**Supplementary data 1: SoV and SoS genome annotation**.

Annotation of all the predicted ORFs in SoV and SoS genomes. Results of HHpred search and PSI-BLAST are provided. BLAST with SoV and SoS ORFs was also performed specifically against SoV, SoS, pSSVx, pSSVi, SEV1 and *S. ohwakuensis* 8-2 genomes, revealing additional homologies. All proteins were modeled using Alphafold3, and those devoid of annotation and with pTM>0.7 were further analyzed using FoldSeek. TMD, Trans-membrane domain; SignalP, signal peptide.

**Supplementary data 2: Coverage SoS variants**.

Coverage and average of the coverage of the genomic regions of SoS genomes which are unique to the three variants SoS1, SoS2 and SoS3. The coverage data corresponds to short read sequencing of DNA extracted from purified SoV and SoS particles.

**Supplementary data 3: Structural proteins**.

Identification of SoV and SoS structural proteins by mass spectrometry.

**Supplementary data 4: *S. tokodaii* genome annotation.**

Classification and annotation of *S. tokodaii* predicted proteins using the archaeal cluster of orthologous genes (arCOG)[7].

**Supplementary data 5: Reads per genome.**

Percentage of genes mapping to each of the cellular, SoV, SoS1, SoS2, SoS3 genomes.

**Supplementary data 6: Expression Yes/No**.

Expression of the predicted *S. tokodaii*, SoV and SoS genes in the dataset.

**Supplementary data 7 RPKM_SoV** and **Supplementary data 8 RPM_SoS.**

Expression of the different SoV (or SoS) genes at each of the timepoints, expressed in RPKM (Reads Per Kilobase per Million reads). On the right is provided a table with the average for each condition. The black bars represent the relative expression of a given gene with respect to the total expression of SoV (or SoS) genes; the color code indicates the relative expression of each gene with respect to time (blue, minimum expression; red, maximum expression).

**Supplementary data 9: SoV and SoS DEGs**.

Results of the different pair-wise comparisons between SoV-infected and co-infected or between SoS-infected and co-infected samples, with the fold change (FC) in logarithmic scale in base 2 and different statistics, including the adjusted p-value.

**Supplementary data 10: Cellular DEGs**.

Results of the different pair-wise comparisons between SoV-infected, SoS-infected or co-infected with non-infected samples, with the fold change (FC) in logarithmic scale in base 2 and different statistics, including the adjusted p-value.

**Supplementary data 11: Cellular DEGs summary.**

Summary of the content of Cellular DEGs table. Each DEG is present in one single line, with the logFC value between two conditions indicated in the columns corresponding to the different pairwise comparisons. The arCOG and HHpred annotations of the cellular DEG genes are indicated.
